# Trastuzumab-Loaded Nano-Contrast Agent Advances HER2+ Breast Cancer Detection

**DOI:** 10.64898/2026.12.29.777331

**Authors:** Ankan Biswas, Taylor Humphrey, Zachary Donald, Margarida Barroso, Manos Gkikas

## Abstract

Molecularly targeted contrast agents offer opportunities to improve cancer detection by combining receptor-specific recognition with enhanced imaging capabilities. Herein, we report the synthesis and evaluation of Trastuzumab-functionalized, polyethylene glycol (PEG)-coated gold nanoparticles (*Tzm*-PEG-AuNPs) as a molecularly targeted contrast platform for HER2+ breast cancer detection. The nanoprobes were synthesized via ligand exchange of dodecanethiol-coated AuNPs with carboxyl-terminated PEG, followed by Tzm conjugation via EDC/NHS-mediated amide coupling. Antibody incorporation was characterized and quantified using thermogravimetric (TGA) analysis and UV-Vis spectroscopy, while transmission electron microscopy revealed an average AuNP core diameter of 3.5 ± 0.5 nm. The targeting and imaging capabilities of *Tzm*-PEG-AuNPs were investigated in three human HER2+ breast cancer cell lines (AU565, BT474, and HCC1954) using fluorescence and conventional brightfield optical microscopy. The nanoprobes demonstrated cellular association and internalization across all three cell lines at 10 μg Au/mL, with small differences in intracellular NP accumulation observed among the examined models. Importantly, NP-treated cells could be distinguished from untreated controls using conventional optical microscopy, highlighting the potential of this approach for accessible, low-cost cell smear detection. Quantitative image analysis demonstrated increased background-corrected median optical density (OD) for all three cell lines following treatment with diagnostic *Tzm*-PEG-AuNPs, consistent with cellular NP uptake. In addition, micro-computed tomography (micro-CT) demonstrated enhanced X-ray contrast in *Tzm*-NP treated AU565 cell pellets, with ∼x3 higher contrast at 500 μg Au/mL compared with 250 μg Au/mL. Collectively, these findings establish *Tzm*-PEG-AuNPs as a promising molecular imaging platform that combines Tzm-mediated HER2 recognition with both optical and X-ray contrast enhancement. This approach warrants further investigation in preclinical HER2+ breast cancer models and clinical histology tissues toward the development of targeted diagnostic and future theranostic applications.

## Introduction

Breast cancer is one of the most commonly diagnosed malignancies worldwide and remains a major cause of cancer-related mortality among women. Molecular characterization of breast tumors, particularly the expression of estrogen receptor (ER), progesterone receptor (PR), and human epidermal growth factor receptor 2 (HER2, also called CD340), plays a critical role in disease classification, prognosis, and therapeutic decision-making.^1–4^ HER2 overexpression is identified in ∼15-20% of breast cancers and is characterized by decreased overall survival and increased metastatic potential/recurrence.^2–4^ Contrary to other member of the ERBB family (receptor tyrosine kinases), HER2 does not have a known ligand. Its activation results from dimerization (hetero- or homo- and autophosphorylation of tyrosine residues) when the HER2 concentration is high, e.g. in breast cancer,^5–8^ and occurs spontaneously, leading to increased cell proliferation and tumorigenesis.^3^ Overexpression of HER2 has been shown to play an important role in the development and progression of certain aggressive types of breast cancer.^1,9,10^ In addition, esophageal, gastric, ovarian, and non-small cell lung cancer subtypes also show overexpression of this receptor.^2,10–13^

Monoclonal antibodies are rapidly emerging as powerful biomolecules driving major advances in drug delivery and cancer therapy.^14–17^ Trastuzumab (Tzm) is one of the FDA-approved recombinant humanized immunoglobulin G (IgG1) monoclonal antibodies that acts against HER2 in breast cancer treatment.^18–20^ A 30 amino acid peptide chain, VARCPSGVKPDLSYMPIWKFPDEEGACQPL (residues 597-626), has been identified as the epitope of HER2, where Tzm’s paratope binds, forming a stable Tzm/ HER2 complex.^21^ According to the Genome entry (D03257), Tzm contains 44 lysines (31 in the heavy chain and 13 in the light chain) and 16 cysteines (11 in the heavy chain, 5 in the light chain) *per primary sequence*, both surface-accessible and buried. These two amino acids are the ones targeted for conjugation with drugs (forming ADCs: antibody/drug conjugates) or fluorescence probes (forming antibody/dye conjugates), due to their nucleophilic pendant ε-amino or thiol groups, respectively.^22,23^ However, all cysteine residues in Tzm are involved in disulfide bonds, comprising interchain and intrachain disulfide bonds. Lysine-targeting conjugation via EDC/NHS-catalyzed amide coupling is therefore the primary option.

Breast cancer screening is widely recognized by clinicians to reduce mortality rates by 20%.^24^ This is mainly operated by mammography (M: low-energy X-rays), X-ray computed tomography (CT), ultrasound, PET or MRI.^25–32^ In addition to being comfortable and less claustrophobic for patients, CT scans have half the cost of MRI scans, rendering them a cost-effective option for patients. In cases where breast tumors cannot be identified (e.g. dense breasts), contrast-enhanced mammography (CEM) or CT (CE-CT) are used. The FDA-approved M/CT contrast probes are *non-specific* blood pool agents – usually small iodine-based molecules such as iohexol (Omnipaque) and iopromide (Ultravist) – that provide enhanced “short-term” CT imaging and target tumors passively. However, they clear fast, require high doses of metal (e.g., 6 g of iodine must be orally consumed for abdominal imaging), and can lead to side effects due to unwanted accumulation to other organs. These probes, in addition, lack specificity and cannot provide longitudinal imaging, which could enable dynamic monitoring of breast tumor growth (disease progression) or shrinkage (theranostics) over time, improving early assessment, detection of recurrence, or treatment response.

By integrating receptor-targeting specificity with the high X-ray attenuation properties of high-atomic-number and high-density metals such as gold (Au with a density of 19.3 g/mL compared to 1.5 g/mL of Ca: calcium), we previously introduced *ligand*-coated PEGylated AuNPs, where ligand was a *fibronectin-mimetic peptide* that binds to the upregulated fibronectin receptors (α5β1 integrins) of triple negative breast cancer (TNBC) cells, can detect TNBC xenograft tumors for up to 21 days post intratumoral injection, unlike saline- and iohexol-treated animals that made tumors radiographically occult. Interestingly, only 0.5 mg Au of the *ligand*-coated nanoprobe was used,^33^ unlike reported values in the range of 5-24 mg Au in mice for iv-administered CT contrast agents (either passive or active tumor targeting).^34–40^ This low-metal probe was cleared *in vivo* mainly via kidneys by day 14, minimizing potential toxicity to other organs, and enabled statistical distinction of breast xenograft tumors in mice by CT in all the examined days compared to controls. *Estradiol*-PEG-AuNPs were also shown to internalize to estrogen receptor positive (ER+) breast cancer cells and aggregates, enhancing their detection.^41^ Small-size NPs coated with a synthetic ligand that binds to G protein-coupled inwardly rectifying potassium channel (GIRK1) ion channel receptors overexpressed in ER+ breast cancer were recently demonstrated as a diagnostic probe for imaging human breast cancer cell smears in glass slides (mimicking cytology) using a plain optical micoscope.^42^

Here, we report the synthesis and characterization of *Tzm*-functionalized PEGylated AuNPs, including quantification of antibody incorporation. We evaluate their cellular association and uptake using anti-*Tzm* immunofluorescence and conventional brightfield microscopy, quantify NP-associated optical contrast in three HER2+ breast cancer cell lines, and compare with HER2- MDA-MB-231 cells to assess preferential accumulation associated with HER2 status. We also examine their X-ray contrast potential by micro-CT imaging of AU565 cell pellets containing *Tzm*-NPs. The primary aim is to establish the feasibility of *Tzm*-PEG-AuNPs for optically detectable labeling of HER2+ breast cancer cells using conventional microscopy. This cellular proof-of-concept provides a basis for future evaluation in clinical cytology smears and histology sections, while the micro-CT studies provide preliminary evidence supporting their investigation as a targeted X-ray contrast agent for *in vivo* imaging.

## Results and Discussion

### Synthesis of Carboxyl-Terminated PEGylated Gold Nanoparticles (HOOC-PEG-AuNPs)

A matrix-free (“one component”^33,41–44^ polymer nanocomposite) water-dispersible contrast probe composed of HOOC-PEG-AuNPs was first synthesized by ligand exchange of dodecanethiol-coated C12-S-AuNPs (11.7 ± 0.3 wt% dodecanethiol incorporation by TGA analysis; **Figure S1**; decomposition temperature: *T_d_ = 301 ± 5 °C*) with excess HOOC-PEG-SH (PEG had a 96.6 ± 0.2 wt% loss with *T_d_* = *416 ± 1 ℃*, TGA in **Figure S2**), followed by precipitation in hexane to remove liberated dodecanethiol. High speed centrifugation (fractionation) was then utilized to remove unbound HOOC-PEG-SH, since free polymeric chains (supernatant) have been found to co-exist with PEGylated NPs, when only dialysis is performed, even for several days.^44^ Purified HOOC-PEG-AuNPs had two weight losses: a 8.5 ± 0.1 wt% loss (*T_d_* = *282 ± 1 ℃*) attributed to the decomposition of remaining C12-SH, and another one with 26.8 ± 0.1 wt% loss (*T_d_* = *403 ± 1 ℃*) due to the decomposition of NP-bound PEG-SH (**Figure 1a**; TGAs are analytically shown in **Figure S3**). This NP engineering allows for the synthesis of a contrast probe with 65 wt% metal content combined with high water dispersibility.

**Figure 1.**
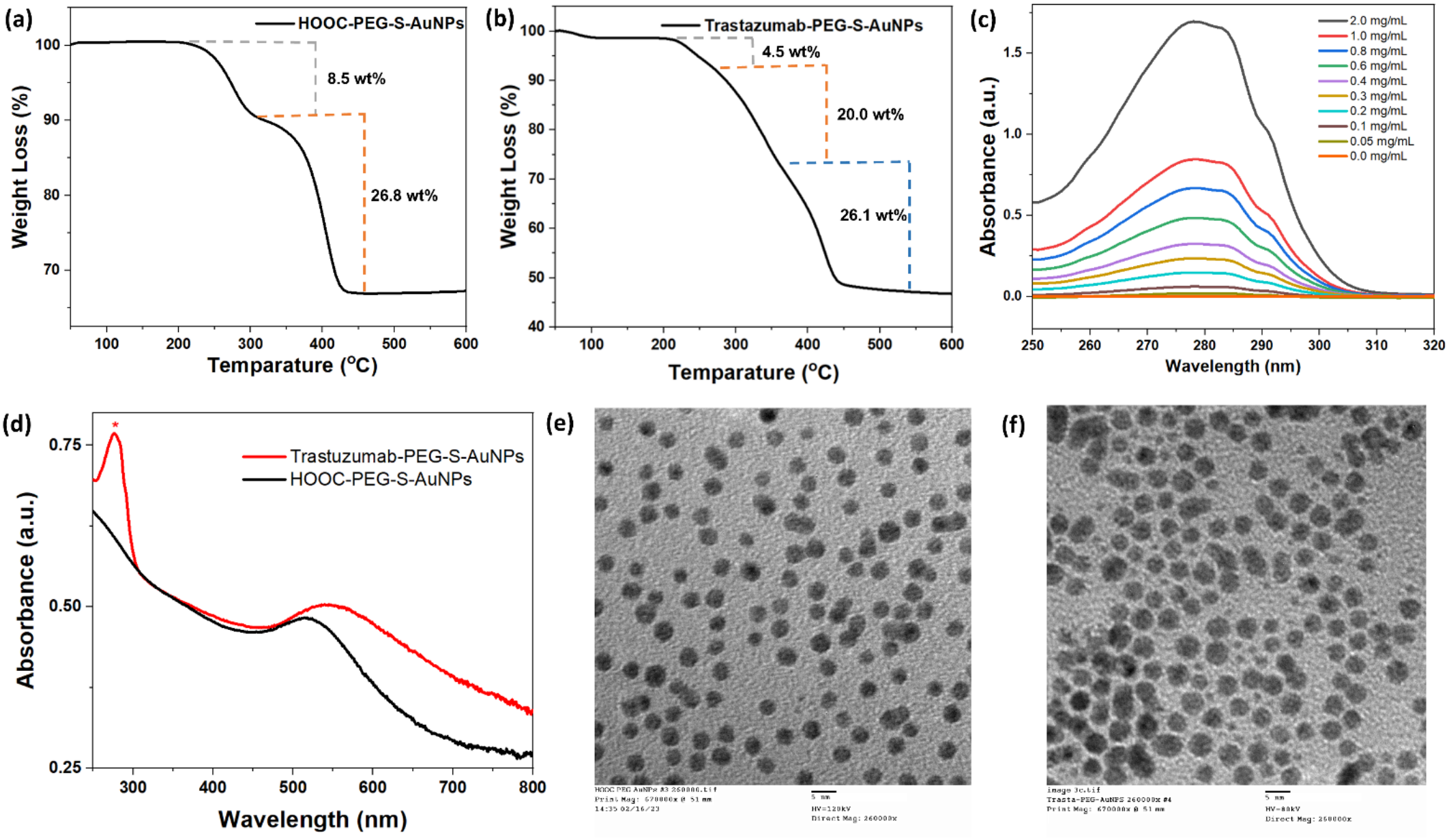
TGA curve of (a) HOOC-S-AuNPs and (b) *Tzm*-PEG-AuNPs; (c) UV-Vis spectra of *Tzm* at different concentration (0-2 mg/mL) in PBS (pH = 7.4); (d) UV-Vis spectra of the two nanoprobes at 0.05 mg/mL and 0.5 mg/mL respectively in PBS (pH = 7.4) normalized at 300 nm; TEM images of (e) HOOC-PEG-AuNPs and (f) *Tzm*-PEG-AuNPs at 0.5 mg/mL.

### Synthesis of *Trastuzumab*-Coated PEGylated Gold Nanoparticles (*Tzm*-PEG-AuNPs)

Matrix-free HOOC-PEG-AuNPs were subsequently conjugated with 25 mg/mL Tzm in PBS (pH = 7.4) via EDC/NHS-catalyzed amide coupling, as shown in **Scheme 1**, followed by Sephadex column purification with PBS (pH = 7.4) to remove unreacted antibody. This strategy was in accordance with reported literature where Tzm at a concentration range of 21-34 mg/mL in PBS (pH = 7.4) was conjugated to materials.^20,46^ Two fractions were obtained post elution of the Sephadex column with PBS (pH=74). The 1^st^ fraction was colored, while the 2^nd^ fraction was transparent - mainly containing unreacted Tzm. The obtained colored fraction was dialyzed over DI water to remove salts, and was then lyophilized to solidify the material. Purified *Tzm*-PEG-AuNPs showed three weight losses (**Figure 1b**, analytically in **Figure S4**). One with a 4.5 ± 0.3 wt% loss (*T_d_* = *241 ± 2 ℃*) due to the decomposition of remaining C12-SH, a 2^nd^ weight loss of 20.0 ± 1.2 wt% (*T_d_* = *337 ± 4 ℃*) due to the decomposition of NP-bound Tzm and a 3^rd^ weight loss of 26.1 ± 0.1 wt% (*T_d_* = *420 ± 1 ℃*) due to the decomposition of NP-bound PEG. The antibody-functionalized step reduced the Au content of the probe to ∼49 wt%. Due to the large size of the Tzm, 2-3 antibodies maximum can decorate the corona of the NP (**Scheme 1**).

The antibody-coated NPs were also examined by UV-Vis spectroscopy. The antibody has an absorption peak at 280 nm due to Phe, Trp, and Tyr residues (**Figure 1c**). HOOC-PEG-AuNPs and *Tzm*-PEG-AuNPs showed a surface plasmon resonance (SPR) peak at 520 nm and 540 nm respectively (**Figure 1d**). *Tzm*-PEG-AuNPs had in addition an absorption peak at 280 nm due to the conjugated antibody (**Figure 1d**). To quantify the amount of antibody in the NP, amide/peptide hydrolysis was performed, which permits cleavage of Tzm from PEGylated AuNPs and fractionation of the polypeptide chains to individual amino acids. *Tzm*-PEG-AuNPs and HOOC-PEG-AuNPs (control) were hydrolyzed with 6 N HCl at 100 °C overnight to break down the amide bonds as well as the peptide bonds of the antibody, the solid NPs particles were spun down, and the supernatant containing amino acids or the negative control were collected, evaporated, dissolved in 1 mL water and quantified over a calibration curve of lysed *Tzm* at the same conditions at 254 nm (absorbance maximum, **Figure S5**). It was found that 5 mg of NPs contained 2 nmol of *Tzm* (2 μΜ based on the calibration curve, **Figure S5**) or 0.4 nmol *Tzm*/mg NP. Considering 20 wt% antibody conjugated to the material and Tzm’s molecular weight of 148,000 g/mol, an amount of 1.35 nmol *Tzm*/mg NP could be calculated by TGA. The AuNP core size of the two different nanoprobes was measured by TEM from different areas of the Formvar/carbon-supported copper grids. The average size of HOOC-PEG-AuNPs was found to be 3.2 ± 0.4 nm (**Figure 1e**, analytically in **Figure S6**), while that of *Tzm*-PEG-AuNPs was 3.5 ± 0.7 nm (**Figure 1f**, analytically in **Figure S7**).

### Concentration-Dependent Uptake of Tzm-PEG-AuNPs into HER2+ Breast Cancer Cells

HER2+ human AU565 breast cancer cells were incubated for 18 h with *Tzm*-PEG-AuNPs at 10, 20, and 40 μg NP/mL (equal to 5, 10, and 20 μg Au/mL; the last expression is used throughout the manuscript to address the metal content in NPs based on TGA experiments) or left untreated (negative control). Cells were fixed with 4% paraformaldehyde, washed with PBS, permeabilized, and immunostained with an anti-*Tzm* antibody (anti-idiotype). Images were acquired using THUNDER widefield fluorescence microscopy with computational clearing. Anti-*Tzm* fluorescence was observed at all examined concentrations (**Figure 2**), with minimal staining in untreated controls, highlighting the significance of *ligand-receptor* mediated NP targeting. Punctate cytoplasmic and perinuclear staining was consistent with vesicular accumulation and internalization of *Tzm*-PEG-AuNPs. *Tzm*-NPs at 10 μg Au/mL showed the highest cellular uptake and thus this concentration was selected for subsequent brightfield imaging experiments.

**Figure 2.**
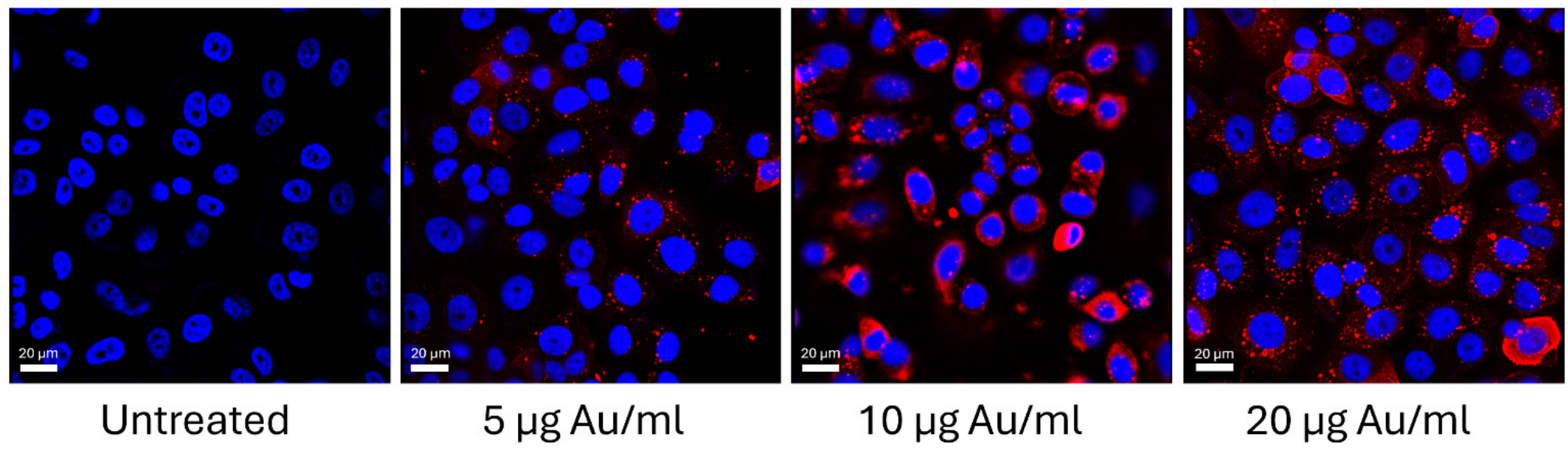
Representative widefield immunofluorescence microscopy images of AU565 cells incubated for 18 h with **(a)** media only and with *Tzm*-PEG-AuNPs at **(b)** 5 μg Au/mL, **(c)** 10 μg Au/mL, and **(d)** 20 μg Au/mL. Post fixation with 4% paraformaldehyde and 3× PBS washings, cells were permeabilized, blocked, and stained with anti-*Tzm* antibody (red) to detect internalized *Tzm,* as shown by intracellular puctate staining. DAPI (blue) was used to stain the nuclei. Images were computationally cleared using Leica Thunder computational clearing.

Potential binding of *Tzm*-PEG-AuNPs to HER2+ cells was further assessed using an optical microscope to mimic a clinically relevant diagnostic procedure. Adherent AU565 cells were incubated for 18 h with *Tzm*-NPs at three concentrations (500, 250, and 10 μg Au/mL) vs. media only, and imaged after two washing steps with PBS to remove unbound NPs. Higher NP concentrations were used for brightfield imaging because this method is less sensitive than fluorescence detection. Additionally, NP concentrations were selected to reflect the concentration range used in fluorescence and micro-CT imaging. *Tzm*-NPs/AU565 cell association was achieved at all the examined concentrations (**Figures 3** and **4**; supplementary images in **Figures S8-S11**). Higher NP–cell association was observed as the concentration increased from 250 μg Au/mL (**Figure 3**; additional images in **Figure S9**) to 500 μg Au/mL (**Figure S10**). We therefore examined whether cell-associated optical contrast remained detectable at ∼25-fold lower concentration (10 μg Au/mL), corresponding to the formulation concentration selected for fluorescence imaging. At this lower concentration, brightfield imaging revealed increased cell-associated dark puncta in AU565 cells compared with their respective untreated controls (**Figure 4a**; additional images in **Figures S11**), demonstrating optical detectability.

**Figure 3.**
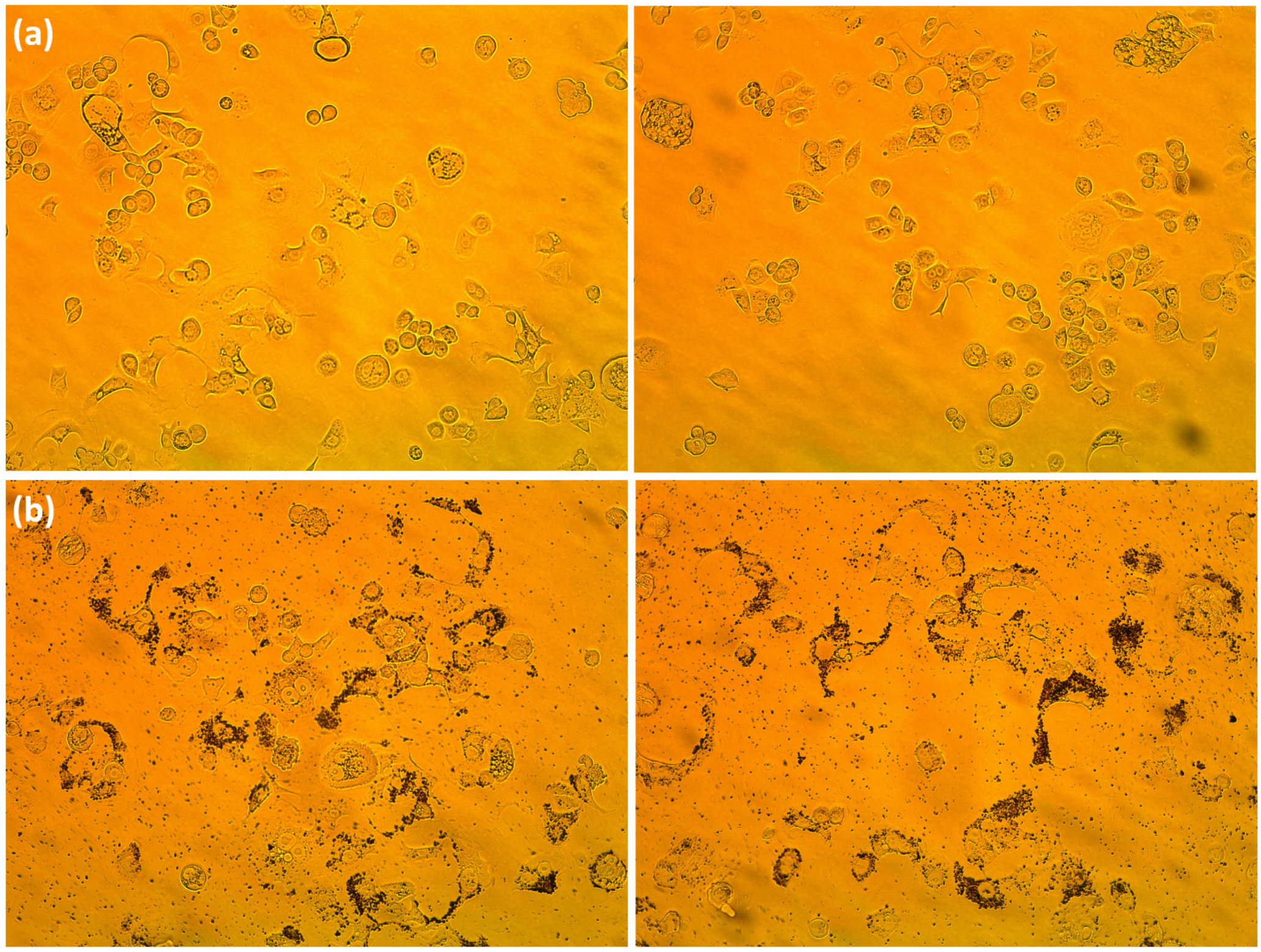
Representative optical microscopy (brightfield) images of adherent HER2+ AU565 cells incubated for 18 h with **(a)** media only and **(b)** with *Tzm*-PEG-AuNPs at 250 μg Au/mL after two PBS washing steps to remove unbound NPs. Two images per each formulation are shown for statistics. Additional images can be found in the SI.

**Figure 4.**
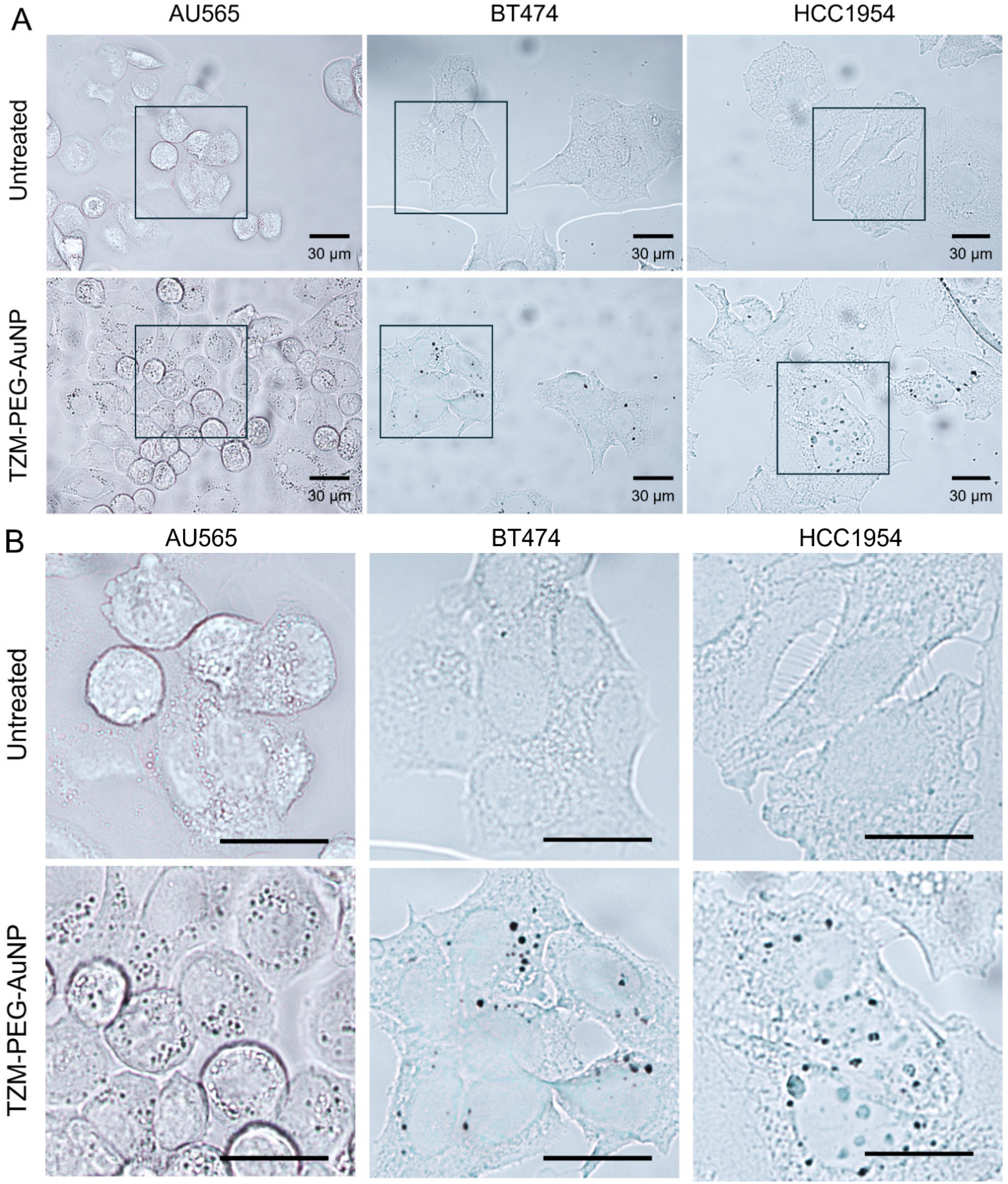
Representative optical microscopy (brightfield) images of adherent HER2+ breast cancer cell lines AU565, BT474, and HCC1954 on coverslips incubated for 18 h with media only (untreated cells; upper panel) and with *Tzm*-PEG-AuNPs at 10 μg Au/mL (lower panel) after fixing with 4% paraformaldehyde and x3 PBS washings to remove unbound NPs. (A) Demagnified and (B) Enlarged regions of interest (black squares shown in A) showing internalized AuNPs as dark intracellular puncta. Scale bar = 30 μm.

To assess whether further cellular accumulation could occur following a second exposure, AU565 cells incubated with *Tzm*-PEG-AuNPs at 10 μg Au/mL for 18 h (“single-hit”) were washed three times with PBS and incubated with fresh *Tzm*-PEG-AuNPs at the same concentration for an additional 18 h (“double-hit”). Increased cell-associated dark puncta following repeat exposure were consistent with greater *Tzm*-PEG-AuNPs internalization in AU565 cells (**Figure S12**). This finding supports ligand–receptor-mediated cellular uptake, with repeated exposure further enhancing *Tzm*-PEG-AuNP accumulation in AU565 cells.

To assess optical detectability across biologically distinct HER2+ breast cancer models, we examined AU565, HCC1954, and BT474 cells. Our unpublished observations indicate that these cell lines have similar total HER2 protein levels but differ in surface HER2 abundance, basal HER2 internalization and accessibility to Tzm. AU565 (HER2+/ER−) cells exhibit higher surface HER2 levels, lower basal HER2 internalization and greater Tzm binding, whereas HCC1954 (HER2+/ER−) cells exhibit lower surface HER2 levels and higher basal HER2 internalization, with BT474 (HER2+/ER+) cells exhibiting intermediate characteristics. Previous work from the Barroso group demonstrated differences in the distribution of Tzm–HER2 complexes between the plasma membrane and intracellular vesicles among cell lines with similar total HER2 protein levels.^47^ Brightfield microscopy revealed increased cell-associated dark puncta in all three NP-treated cell lines relative to their respective untreated controls after incubation at 10 μg Au/mL for 18 h (**Figure 4**; additional images in **Figures S11, S13, and S14**). These findings demonstrate that *Tzm*-PEG-AuNP-associated optical contrast is detectable across HER2+ breast cancer cells with differing receptor distribution, internalization characteristics, and ER status.

To quantify the treatment-associated optical contrast, background-corrected median OD was measured in equal-sized cellular regions of interest (ROIs) selected using consistent criteria in untreated and *Tzm*-PEG-AuNP-treated cells. Measurements were performed on acquired images and processed using identical settings. Increased background-corrected median OD in *Tzm*-NP-treated cells relative to untreated cells was interpreted as increased NP-associated cellular optical contrast, consistent with cellular accumulation of NP-associated material. Differences among cell lines were evaluated descriptively, recognizing their distinct cellular morphologies. All three cell lines exhibited increased background-corrected median OD following treatment with *Tzm*-PEG-AuNPs, consistent with cellular NP uptake. BT474 and AU565 cells exhibited the greatest difference in background-corrected median OD with ΔOD of **0.018** (BT474) and **0.015** (AU565) respectively, followed by **0.008** (HCC1954), as shown in **Figure S15**. The following values were obtained: <u>AU565 cells</u>, median background-corrected OD_cells,corr._ of untreated cells = −0.003 (Q1–Q3: −0.005 to 0.004), and median background-corrected OD_NP-cells,corr._ of *Tzm*-PEG-AuNP-treated cells = 0.012 (Q1–Q3: 0.007 to 0.020); <u>BT474 cells</u>, median background-corrected OD_cells,corr._ of untreated cells = −0.003 (Q1–Q3: −0.005 to 0.001), and median background-corrected OD_NP-cells,corr._ of *Tzm*-PEG-AuNP-treated cells = 0.015 (Q1–Q3: 0.008 to 0.022); <u>HCC1954 cells</u>, median background-corrected OD_cells,corr._ of untreated cells = 0.005 (Q1–Q3: 0.002 to 0.008), and median background-corrected OD_NP-cells,corr._ of *Tzm*-PEG-AuNP-treated cells = 0.013 (Q1–Q3: 0.010 to 0.014).

To assess whether *Tzm*-PEG-AuNP accumulation was associated with HER2 status, HER2+ AU565 cells were compared with cultured HER2-low/negative MDA-MB-231 cells under matched treatment and imaging conditions. Following incubation with *Tzm*-PEG-AuNPs at 10 μg Au/mL, MDA-MB-231 cells exhibited substantially fewer NP-associated dark puncta than AU565 cells, with the observed puncta being difficult to distinguish from those in the negative control (**Figure S16**). These findings are consistent with preferential accumulation in HER2+ cells and support a contribution of HER2-mediated uptake, although differences between cell lines may also influence NP accumulation.

### Micro-CT Detection of *Tzm*-PEG-AuNP-Associated Contrast in AU565 Cell Pellets

The X-ray contrast potential of *Tzm*-PEG-AuNPs was evaluated by micro-CT imaging of AU565 cell pellets following incubation with the nanoprobes and washing to remove unbound material. The AuNP core provides the X-ray attenuation, while the conjugated Tzm is intended to promote association with HER2-expressing cells. NP-treated cell pellets exhibited increased CT contrast relative to untreated controls and were clearly distinguished from cells at both 250 and 500 μg Au/mL (**Figure 5**). Quantification using the same ROI indicated x3 higher CT contrast for *Tzm*-PEG-AuNPs at 500 μg Au/mL compared to 250 μg Au/mL (**Figure 5**). These findings demonstrate the feasibility of detecting *Tzm*-PEG-AuNP-associated contrast in cell pellets using X-ray imaging techniques such as CEM and CT.

**Figure 5.**
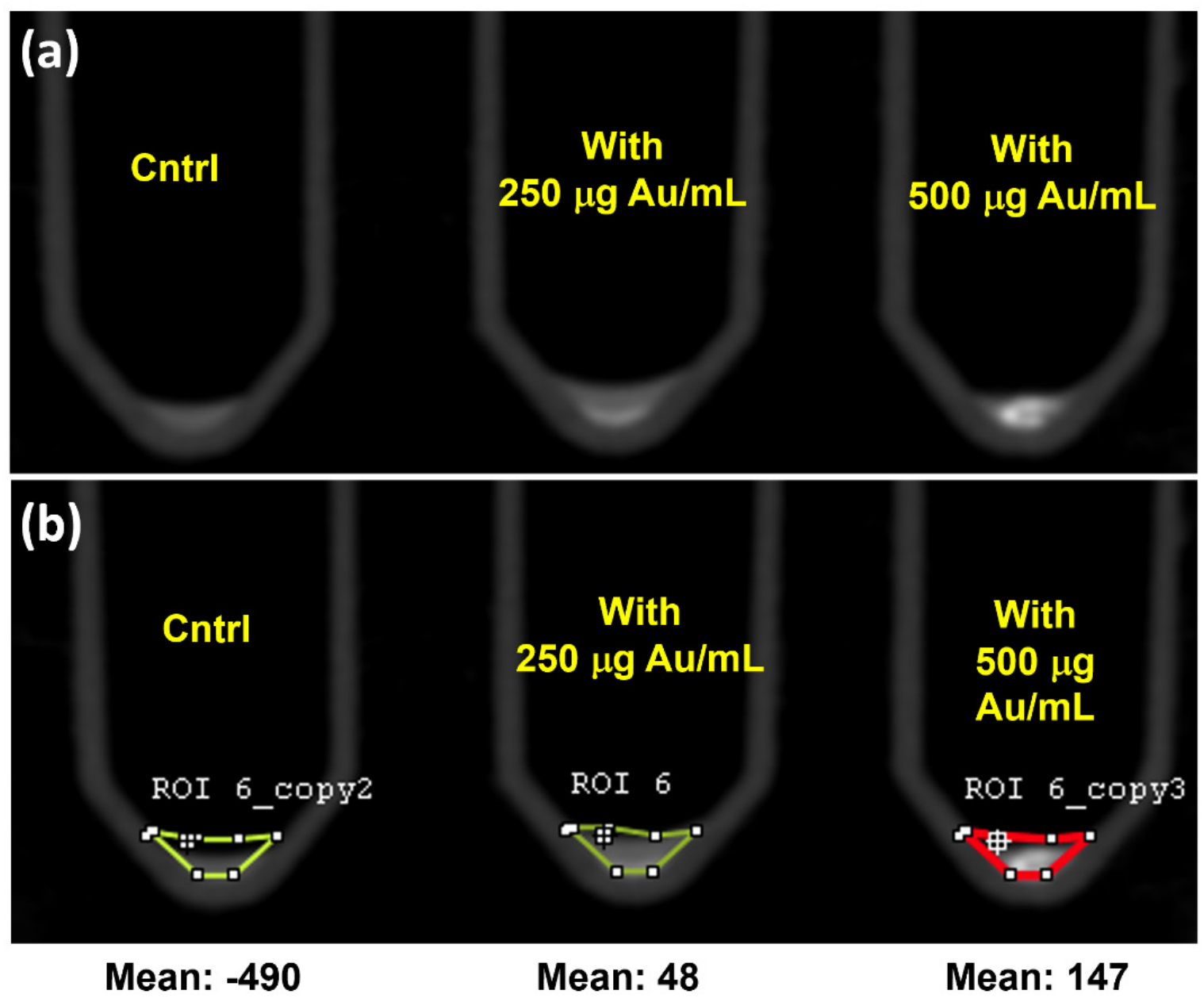
CT images of HER2+ AU565 cell pellets incubated (from left to right) with media only and with *Tzm*-PEG-AuNPs at 250 μg Au/mL and 500 μg Au/mL, followed by x2 washings to remove unbound NPs. Images are shown (a) without and (b) with the ROIs.

Achieving similar contrast in tumors could enable multi-fold signal enhancement *in vivo*, allowing for early detection and potentially identification of micro-tumors that are difficult to trace. It is important to note that commercial, non-specific CT contrast agents, often fail to improve tumor visualization in small animals. The group of Barroso previously explored the behavior of intravenously-administered Isovue-370 (Iopamidol) and ExiTron Nano 12000 (an alkaline earth metal NP-based agent) in HER2+ and TNBC xenograft models by photon-counting micro-CT and showed negligible signal improvement by both agents,^46^ while the Gkikas’s group obtained a similar outcome with intratumorally-administered Iohexol in TNBC xenograft tumors, unlike receptor-targeting PEGylated AuNPs.^33^

Among the HER2-targeted therapies,^16^ Tzm (Herceptin) has shown significant clinical outcomes in HER-2+ breast cancer treatment. However, Tzm was used only for imaging/visualization purposes in our study. Taking advantage of the multiple lysines of Tzm (32 in the heavy chain and 13 in the light chain; these numbers include both surface-accessible and buried), HOOC-PEG-AuNPs were conjugated with the antibody via EDC/NHS-catalyzed amide coupling, following a similar conjugation route to fluorescently labeled antibodies (e.g., Alexa-labeled Tzm). Despite the expected heterogeneity of lysine-mediated conjugation, the resulting preparation retained detectable *Tzm*-NP association with three different HER2+ cell lines. Conjugation through cysteine residues that could potentially result in more homogeneous antibody conjugates was not possible due to the absence of free cysteines in Tzm.

Hainfield was the first to report the preparation of *Tzm*-PEG_3K_-AuNPs of ∼15 nm for targeting HER2+ breast cancer in mice.^40^ However, despite its significance as the first reported study, the whole HER2+ tumor uptake was similar to that of uncoated-NPs, with higher contrast achieved only in the periphery of the tumor (examination of the HER2+/HER2- ratio).^40^ In addition, the antibody was not quantified, while the amount of metal injected *in vivo* was 22 mg Au. A heterogenous contrast probe of ∼30 nm PEGylated AuNPs containing a mixture of 85% mPEG and 15% anti-EGFR on the corona were previously reported by the group of Popovtzer as a targeting agent of squamous cell carcinoma (SCC) that overexpress EGFR.^37^ In that study, the benefits of active vs. passive tumor targeting using *ligand*-NPs were highlighted, as well as the slower clearance kinetics compared to uncoated-NPs, favoring long-life imaging required for disease detection via CT. ^37^ Direct comparisons of imaging performance across formulations are limited by differences in particle size, targeting ligand, administration route, dose, tumor model and CT acquisition conditions.

Diagnostic/theranostic NPs that provide imaging contrast distinguishable from surrounding biological fluids, tissues, and bone, and preferentially associate with HER2-expressing cells, could be valuable for preclinical detection of breast tumors, including small lesions. *Tzm*-coated NPs interact with HER2+ breast cancer cells, in a manner consistent with Tzm–HER2 binding and subsequent uptake, producing cell-associated dark puncta detectable conventional brightfield microscopy. Complementary evidence includes anti-Tzm immunofluorescence and enhanced micro-CT contrast in treated cell pellets. The greater NP-associated optical contrast observed in AU565 cells suggests that receptor accessibility and antibody-induced trafficking may influence the cellular uptake of targeted nanoparticles beyond differences in total HER2 expression. Moreover, detection by conventional brightfield microscopy could support the development of low-cost diagnostic assays in settings with limited resources, including rural hospitals and medical centers with limited access to specialized imaging equipment. In addition, administered NPs that target specifically HER2+ tumors could provide pronounced CT signal enhancement relative to controls, emerging as highly promising M/CT contrast probes, similarly to previously reported *fibronectin-mimetic peptide*-coated PEGylated AuNPs that achieved x3-4-fold micro-CT enhancement in in TNBC xenograft tumors, unlike the iodinated agent iohexol that could not detect tumors and had similar CT signal to that of saline.^33^ The next step will be the evaluation of *Tzm*-loaded NPs in an HER2+ tumor xenograft model to determine longitudinally by CT the retention of this nanoprobe in tumors, followed by distribution/histology to track the NP fate. We envision that a single injection of our molecular imaging probe at low metal amounts will be able to highlight the tumor, providing multi-fold CT signal enhancement compared to controls (uncoated NPs, saline, and naïve mice). In addition, the theranostic effect of *Tzm*-NPs can be explored towards tumor elimination.

## Conclusions

We report the synthesis and physicochemical characterization of *Tzm*-PEG-AuNPs as a molecularly targeted contrast platform for HER2+ breast cancer detection. The nanoprobes demonstrated cellular association and internalization across three human HER2+ breast cancer cell lines (AU565, BT474, and HCC1954), even at 10 μg Au/mL. Differences in NP-associated optical contrast among these cell lines may reflect heterogeneity in HER2 accessibility and receptor trafficking. Importantly, NP-treated cells could be distinguished from untreated controls using conventional brightfield optical microscopy, demonstrating the potential of this approach for accessible, low-cost cellular detection. Quantitative image analysis further confirmed increased intracellular NP-associated optical signals relative to untreated controls for all three HER2+ cell lines. Beyond optical detection, micro-CT demonstrated concentration-dependent X-ray contrast enhancement in *Tzm*-NP-treated AU565 cell pellets, with ∼3x higher contrast at 500 μg Au/mL compared with 250 μg Au/mL. Collectively, these findings establish *Tzm*-PEG-AuNPs as a promising molecular imaging platform that combines Tzm-mediated HER2 recognition with the optical detectability and X-ray attenuation properties of AuNPs. Future studies will investigate the targeting specificity, tumor accumulation, biodistribution, and retention of *Tzm*-NPs in HER2+ breast cancer xenograft models to evaluate their longitudinal *in vivo* imaging performance. Further investigations will also explore the potential of this platform as a theranostic agent, extending its utility beyond molecular detection and towards targeted cancer imaging and treatment. In addition, the ability to optically detect and statistically differentiate human HER2+ breast cancer tissue specimens from other subtypes as well as from benign tumors will be explored.

## Materials and Methods

### Materials

Dodecanethiol-functionalized gold nanoparticles were purchased from Nanoprobes Inc. Carboxymethyl-PEG-thiol (HOOC-PEG-SH; 5,000 g/mol) was purchased from Laysan Bio Inc. Trastuzumab was purchased from Biosynth International, Inc. Anti-Trastuzumab (Anti-Idiotype Antibody; catalog number MAB95471) was purchased from R&D systems. Anti-rabbit AF 568 secondary antibody was purchased from Abcam (catalog number ab175694). Fetal bovine serum (FBS), penicillin, streptomycin, AU565, HCC1954, and BT474 human HER2+ breast cancer cells as well as MDA-MB-231 (TNBC) cells were acquired from ATCC.

### Experimental Section

#### Synthesis of Carboxyl-Terminated PEGylated Gold Nanoparticles (HOOC-PEG-AuNPs)

PEGylated AuNPs were prepared by ligand exchange of C12-S-AuNPs with excess HOOC-PEG-SH. 200 mg of HOOC-PEG-SH (*M*_n_ = 5,000 g/mol per manufacturer) were dissolved in 6 mL DCM and equilibrated at room temperature. Subsequently, a 4 mL DCM solution of C12-S-AuNPs (64 mg, 89% metal per TGA = 57 mg Au) was added dropwise (the polymer concentration was reduced to 2 wt%), followed by continuous stirring at room temperature overnight. The solvent was then evaporated; the mixture was dispersed in the minimum amount of DCM (1-2 mL) and precipitated in hexane to remove liberated dodecanethiol. The product (∼245 mg) was then dispersed in DI water at 10 wt% and centrifuged at 20,000 rpm for 3 h at 8 °C to remove unbound PEG-SH (supernatant), concentrating the HOOC-PEG-AuNP precipitate. The final pellet (∼97 mg) was collected and dried under vacuum overnight at RT. Every step was monitored by TGA. The collected PEG-coated AuNPs were highly soluble in water. Addition of toluene showed clear transfer to the aqueous phase, unlike C12-S-AuNPs.

#### Synthesis of Trastuzumab-loaded PEGylated Gold Nanoparticles (*Tzm*-PEG-AuNPs)

HOOC-PEG-AuNPs (50 mg, 27 wt% PEG, => 13.5 mg PEG in Au, => 2.7 ×10^-6^ moles –COOH since PEG is 5,000 mg/mmol) was dissolved in 1 mL PBS (pH = 7.4) and sonicated for 5-10 mins until well-dispersed. Subsequently, EDC*HCl (2.1 mg, 1.1×10^-5^ moles, 191.7 g/mol, 4 eq.) was added and was left to react under stirring. After 10 mins, NHS (1.3 mg, 1.1 ×10^-5^ moles, 115.09 g/mol, 4 eq.) was added. The mixture was sonicated for 5 mins and was left to react for another 20 mins. After that, 1 mL of a 25 mg/mL Tzm solution (25 mg, 17.2×10^-5^ moles, 145,500 mg/mmol, 64 eq.) was added in the reaction mixture and was left to react overnight. The mixture was purified with a G25 Sephadex column, with PBS (pH = 7.4) as the mobile phase to remove unreacted NP and antibody. The 1^st^ fraction (colored) was collected. It was then dialyzed over DI water to remove salts from PBS and lyophilized to solidify the material.

#### Hydrolysis of Tzm-PEG-Gold Nanoparticles (Quantification of Tzm in NPs)

5 mg of *Tzm*-PEG-AuNPs or HOOC-PEG-AuNPs (control) were dispersed in 1 mL of 6 N HCl and the mixture was heated at 100 °C overnight in a heating block (dry bath) to break down the amide bond and the peptide bonds of the antibody and release the amino acids. Post evaporation of the aqueous acidic solution, the remaining solid was dispersed in 1 mL DI water and centrifuged x2 at 4,000 rpm (3,724 g) for 20 mins at 25 ℃ to remove any solid particles and obtain the hydrolyzed clear solution. UV-Vis spectrum was then recorded to quantify amino acids that are UV-active including Tyr, Phe, and Trp . To build the calibration curve, 2 mg of *Tzm* were dissolved in 1 mL of 6 N HCl, and hydrolyzed at the same conditions as above. Diluted concentrations of antibody in water in the range of 0-3.38 μM (with respect to the initial Tzm concentration before hearing) were prepared and the absorbance at 254 nm was measured.

#### Cell Culture and Fluorescence Detection of *Tzm*-PEG-AuNPs in HER2+ Breast Cancer Cells

HER2+ human AU565 breast cancer cells were maintained in RPMI 1640 medium supplemented with 10% FBS and 50 units/mL (50 μg/mL) of penicillin/streptomycin. 30,000 cells/well were plated on 8 well μ-slides and incubated at 37 °C and 5% CO₂ for 24 h. Cells were then incubated with *Tzm*-PEG-AuNPs at 10, 20, or 40 μg/mL (equal to 5, 10, and 20 μg Au/mL) or left untreated for 18 h. Cells were then washed 3x with PBS and fixed with 4% paraformaldehyde for 15 min at 37 °C and 5% CO₂. Fixed AU565 cells were permeabilized, blocked, and incubated with the anti-*Tzm* primary antibody (diluted 1:1000) overnight at 4°C, followed by incubation with an Alexa Fluor 568-conjugated secondary antibody for 1 h at room temperature.^47^ Cells were also stained using the nuclear marker DAPI. Images were captured on Leica Thunder widefield microscope using a 63x objective with identical settings across all samples. Images were computationally cleared using the Thunder Instant Computational Clearing.

#### Cell Culture and Optical Microscope Detection of *Tzm*-PEG-AuNPs in HER2+ AU565 and HER2- MDA-MB-231 Breast Cancer Cells

(Gkikas lab). Human HER2+ AU565 breast cancer cells were cultured at a starting density of 2 x 10^5^ cells/mL for two days at 37 °C with 5% CO_2_ in three different tissue culture treated 12-well plates in RPMI medium supplemented with 10% FBS and 0.5% streptomycin and penicillin. Media was then decanted and 1 mL of i) RPMI medium or *Tzm*-PEG-AuNPs at ii) 250 μg Au/mL or iii) 500 μg Au/mL in RPMI medium were added and incubated for one day. Solutions were then decanted; the wells were washed x2 with PBS and imaged under an optical microscope. MDA-MB-231 cells were cultured at the same conditions in DMEM media, and incubated with *Tzm*-PEG-AuNPs at 10 μg Au/mL for 18 h, followed by x2 PBS washings. The *Tzm*-NP treated cells were compared with media-treated cells.

#### Cell Culture and Optical Microscope Detection of *Tzm*-PEG-AuNPs in HER2+ Breast Cancer Cells

(Barroso lab). AU565 and HCC1954 cells were maintained in RPMI 1640 medium supplemented with 10% FBS and 50 units/mL (50 μg/mL) of penicillin/streptomycin. BT474 cells were maintained in HybriCare medium supplemented with 10% FBS and 50 units/mL (50 μg/mL) of penicillin/streptomycin. All cell lines were used within passage 10 to prevent any changes in the phenotypic characteristics. 30,000 cells/well were plated on 8 well μ-slides and incubated at 37 °C and 5% CO₂ for 24 h. Cells were then incubated with *Tzm*-PEG-AuNPs at 20 μg/mL (10 μg Au/mL) for 18 h (“single-hit” experiment) or left untreated (control). Cells were then washed x3 with PBS and fixed with 4% paraformaldehyde for 15 mins at 37 °C and 5% CO₂. For the “double-hit” experiment, AU565 cells were seeded and incubated with *Tzm*-NPs as described above, washed x3 with PBS, and incubated with fresh *Tzm*-PEG-AuNPs at 10 μg Au/mL for an additional 18 h. Cells were then washed x3 with PBS and fixed with 4% paraformaldehyde for 15 min at 37 °C and 5% CO₂. For brightfield imaging fixed cells were taken to an Olympus BX80 upright microscope using the 40x objective.

#### Quantification of Intracellular *Tzm*-NPs within HER2+ Cells

Optical images were first converted to 8-bit grayscale, and intracellular *Tzm*-NP accumulation (black dots) in treated and untreated cells was quantified using the Uncalibrated OD function in ImageJ. For each cell, the mean optical density (OD), obtained from the ImageJ-reported Mean measurement, represents the average pixel intensity within the corresponding cellular ROI. The median OD values across the selected cells were then calculated separately for untreated and *Tzm*-PEG-AuNP-treated cells.

The following equations were used for background correction and NP signal quantification:

Median OD_cells,corr._ = Median (OD_cells_ - Median OD_background,cells_)

Median OD_NP-cells,corr._ = Median (OD_NP-cells_ - Median OD_background,NP-cells_)

Difference in Median OD (each cell line), ΔOD = Median OD_NP-cells,corr._ - Median OD_cells,corr._

Results are presented as median values accompanied by the interquartile range (IQR), calculated as Q3 − Q1, where Q1 and Q3 represent the 25th and 75th percentiles, respectively.

### Micro-CT Study of *Tzm*-PEG-AuNPs with HER2+ Breast Cancer Cells

AU565 human breast cells grown for two days into 12-well plates at an initial density of 2 x 10^5^ cells/mL (0.33 mL of cells were diluted with 0.67 mL media). Then, 1 mL of medium only or *Tzm*-PEG-AuNPs supplemented in medium at the same volume were added and incubated for one day at 250 μg Au/mL and 500 μg Au/mL. The cell pellets were then trypsinized, transferred to a 2 mL plastic conical tube, centrifuged to remove unbound AuNPs, redispersed and washed with PBS x2, fixed with 4% paraformaldehyde, washed with DI water x2, and imaged on a MILabs VECTor^6^ CT^UHR^ dual-energy micro-CT at the following scanning parameters: 50 keV, 0.21 mA current, 70 sec exposure time, total image time 3-6 min. All images were set at the same color scale, gray <-1000,3000>.

### Characterization

For **TGA** analysis, the samples were vacuum-dried overnight at room temperature before the analysis, and measured (in triplicate) on a Mettler Toledo TGA thermal analyzer at a heating rate of 20 °C/min under N_2_, from 50–600 ^◦^C. **UV-Vis** images were collected on a Thermo Scientific Evolution 60s between 250-800 nm. **TEM** images were collected on a Philips CM12 electron microscope operated with an acceleration voltage of 120 kV. TEM sample for C12-S-AuNPs were prepared at 0.5 mg/mL in hexane, while HOOC-PEG-AuNPs and *Tzm*-PEG-AuNPs were prepared in water at 0.5 mg/mL. To estimate core size, more than 200 NPs were measured and analyzed with ImageJ. **Fluorescence** images were collected on a Leica THUNDER widefield microscope (Barroso lab) at excitation/ emission 578/602 nm. **Optical microscopy** images were collected on an Accu-Scope EXC-400 HD Digital model (Gkikas lab) and on an Olympus BX80 upright microscope (Barroso lab).

## SUPPLEMENTARY MATERIALS

Figures **S1-S16** are available online at xxx.

## ACKNOWLEDGMENTS

This research was funded by the Massachusetts Life Science Center – Women’s Health Collaboration Program grant (PI: Gkikas). The content is solely the responsibility of the authors and does not reflect the opinions of the sponsor. The authors would like to express their appreciation to Prof. Mary Rusckowski (UMass Chan Medical School) for helping us with Fig. 5. We would like to thank Wendy Gavin, Dr. Mingli Hou, and Dr. Anna-Maria Routsi (UML Core Research Facilities). Dr. Guoxin Rong (CILS Core Facility, Northeastern University) is also appreciated. Prof. Barroso would like to acknowledge the support of the AMC imaging core for some of the image acquisition and analysis work. This work was funded in part by the National Institutes of Health grants NIH R01 CA308771 and R01 CA271371.

---

**Scheme 1.**
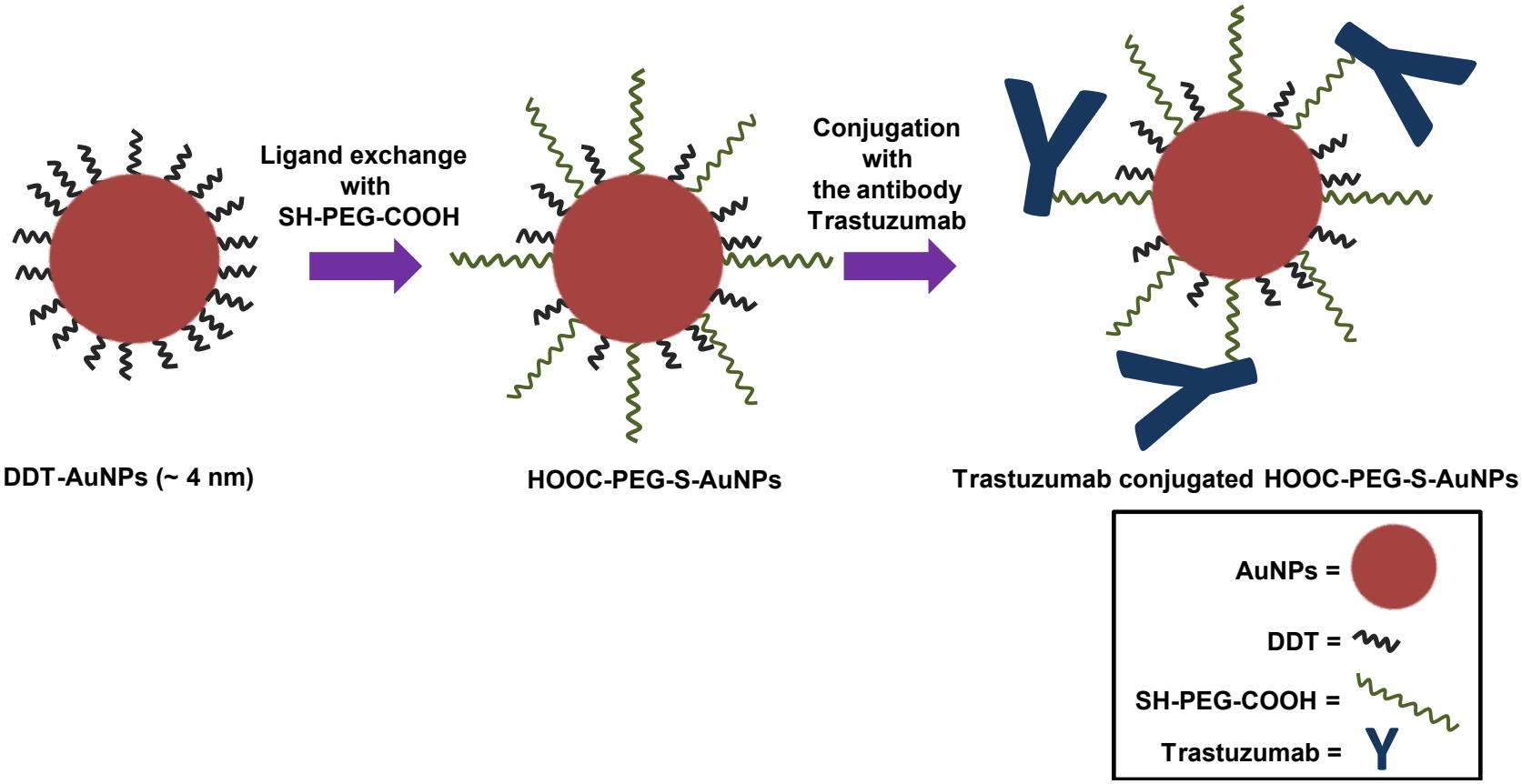
Preparation of *Tzm-*PEG-AuNPs as an X-ray CT contrast agent for identification of HER2+ breast cells/tumors.

## REFERENCES

1 Slamon DJ, Clark GM, Wong SG, Levin WJ, Ullrich A, McGuire WL. Human Breast Cancer: Correlation of Relapse and Survival With Amplification of the HER-2/neu Oncogene. Science 1987, 235, 177–182.

2 Meric-Bernstam, F.; Hung, M. C. Advances in Targeting Human Epidermal Growth Factor Receptor-2 Signaling for Cancer Therapy. *Clinic*. Cancer Res. 2006, 12, 6326–6330.

3 Iqbal N, Iqbal N. Human Epidermal Growth Factor Receptor 2 (HER2) in Cancers: Overexpression and Therapeutic Implications. Mol Biol Int. 2014, 2014, 852748.

4 Francis, I. M.; Altemaimi, R. A.; Al-Ayadhy, B.; Alath, P.; Jaragh, M.; Mothafar, F. J.; Kapila, K. Hormone Receptors and Human Epidermal Growth Factor (HER2) Expression in Fine-Needle Aspirates from Metastatic Breast Carcinoma: Role in Patient Management. J. Cytol. 2019, 36, 94–100.

5 Hsu JL, Mien-Chie. The Role of HER2, EGFR, and Other Receptor Tyrosine Kinases in Breast Cancer. Cancer Metastasis Rev. 2016, 35, 575–588.

6 Graus-Porta D, Beerli RR, Daly JM, Hynes NE. ErbB-2, the Preferred Heterodimerization Partner of All ErbB Receptors, is a Mediator of Lateral Signaling. EMBO J. 1997, 16, 1647−1655.

7 Marchio C, Annaratone L, Marques A, Casorzo L, Berrino, E., Sapino, A., Evolving Concepts in HER2 Evaluation in Breast Cancer: Heterogeneity, HER2-low Carcinomas and Beyond. Semin. Cancer Biol. 2021, 72, 123−135.

8 Moasser MM. The Oncogene HER2: Its Signaling and Transforming Functions and Its Role in Human Cancer Pathogenesis. Oncogene, 2007, 26, 6469−6487.

9 Costa RLB, Czerniecki BJ. Clinical Development of Immunotherapies for HER2+ Breast Cancer: a Review of HER2-Directed Monoclonal Antibodies and Beyond. NPJ Breast Cancer. 2020, 6, 10.

10 Slamon, D. J.; Godolphin, W.; Jones, L. A.; Holt, J. A.; Wong, S. G.; Keith, D. E.; Levin, W. J.; Stuart, S. G.; Udove, J.; Ullrich, A. Studies of the HER-2/neu Proto-Oncogene in Human Breast and Ovarian Cancer. Science 1989, 244 (4905), 707–712.

11 Yoon, H. H.; Shi, Q.; Sukov, W. R.; Wiktor, A. E.; Khan, M.; Sattler, C. A.; Grothey, A.; Wu, T. T.; Diasio, R. B.; Jenkins, R. B.; Sinicrope, F. A. Association of HER2/ErbB2 Expression and Gene Amplification with Pathologic Features and Prognosis in Esophageal Adenocarcinomas. Clin. Cancer Res. 2012, 18, 546–554.

12 Gravalos, C.; Jimeno, A. HER2 in Gastric Cancer: A New Prognostic Factor and a Novel Therapeutic Target. Ann. Oncol. 2008, 19 (9), 1523–1529.

13 Peters S, Zimmermann S, Targeted Therapy in NSCLC Driven by HER2 Insertions. Transl. Lung Cancer Res. 2014, 3, 84–88

14 Moynihan K. D.;, et al. Eradication of Large Established Tumors in Mice by Combination Immunotherapy that Engages Innate and Adaptive Immune Responses. Nat. Med. 2016, 22, 1402–1410.

15 Irvine, D. J.; Dane, E. L. Enhancing Cancer Immunotherapy with Nanomedicine. Nat. Rev. Immunol. 2020, 20, 321–334.

16 Zhang, Y.; Li, N.; Suh, H.; Irvine, D. J. Nanoparticle Anchoring Targets Immune Agonists to Tumors Enabling Anti-Cancer Immunity without Systemic Toxicity. Nat. Commun. 2018, 9, 6.

17 Zahavi, D.; Weiner, L. Monoclonal Antibodies in Cancer Therapy. Antibodies, 2020, 9, 34.

18 Valabrega G, Montemurro F, Aglietta M. Trastuzumab: Mechanism of Action, Resistance and Future Perspectives in HER2-Overexpressing Breast Cancer. Ann Oncol. 2007, 18, 977–984.

19 Boekhout AH, Beijnen JH, Schellens JHM. Trastuzumab. Oncologist 2011, 16, 800–810.

20 Rudkouskaya A, Smith JT, Intes X, Barroso M. Quantification of Trastuzumab–HER2 Engagement In Vitro and In Vivo. Molecules, 2020, 25, 5976.

21 Cho HS, Mason K, Ramyar KX, Stanley AM, Gabelli SB, Denney DW Jr, Leahy DJ. Structure of the extracellular region of HER2 alone and in complex with the Herceptin Fab. Nature 2003, 421, 756–760.

22 Moreau M, Raguin O, Vrigneaud J, Collin B, et al. DOTAGA-Trastuzumab. A New Antibody Conjugate Targeting HER2/Neu Antigen for Diagnostic Purposes. Bioconjugate Chem., 2012, 23, 1181−1188.

23 Graziani EI, et al. PF-06804103, A Site-specific Anti-HER2 Antibody–Drug Conjugate for the Treatment of HER2-expressing Breast, Gastric, and Lung Cancers Mol Cancer Ther. 2020, 19, 2068–2078.

24 Marmot, M. G.; Altman, D. G.; Cameron, D. A.; Dewar, J. A .; Thompson, S. G.; Wilcox, M. The Benefits and Harms of Breast Cancer Screening: An Independent Review. Br. J. Cancer. 2013, 108, 2205– 2240.

25 Momose A, Takeda T, Itai Y, Hirano K. Phase-Contrast X-ray Computed Tomography for Observing Biological Soft Tissues. Nat. Med. 1996, 2, 473–475.

26 Paulus MJ, Gleason SS, Kennel SJ, Hunsicker PR, Johnson DK. High Resolution X-ray Computed Tomography: an Emerging Tool for Small Animal Cancer Research. Neoplasia 2000, 2, 62–70.

27 Kalender WA. X-ray Computed Tomography. Phys. Med. Biol. 2006, 51, R29–R43.

28 Kuhl CK, Schrading S, Leutner CC, Morakkabati-Spitz N, Wardelmann E, Fimmers R, Kuhn W, Schild HH. Mammography, Breast Ultrasound, and Magnetic Resonance Imaging for Surveillance of Women at High Familial Risk for Breast Cancer. J. Clin. Oncol. 2005, 23, 8469–8476.

29 Zangheri B, Messa C, Picchio M, Gianolli L, Landoni C, Fazio F. PET/CT and Breast Cancer. Eur. J. Nucl. Med. Mol. Imaging 2004, 31, S135–S142.

30 Rosen EL, Eubank WB, Mankoff DA. FDG PET, PET/CT, and Breast Cancer Imaging. Radiographics 2007, 27, S215–S229.

31 Kelly KM, Dean J, Comulada WS, Lee SJ. Breast Cancer Detection Using Automated Whole Breast Ultrasound and Mammography in Radiographically Dense Breasts. Eur. Radiol. 2010, 20, 734–742.

32 Morrow M, Morris E. MRI for Breast Cancer Screening, Diagnosis, and Treatment. Lancet 2011, 378, 1804–1811.

33 Ramesh, K.; Truong, A.; Wang, Y.; Rusckowski, M.; Gkikas, M. Ligand-Specific Nano-Contrast Agents Promote Enhanced Breast Cancer CT Detection at 0.5 mg Au. Int. J. Mol. Sci. 2022, 23, 9926.

34 Hainfield JF, Slatkin DN, Focella TM, Smilowitz HM. Gold nanoparticles: a new X-ray contrast agent. Br. J. Radiol. 2006, 79, 248–253.

35 Cormode DP, Skajaa T, van Schooneveld MM, Koole R, Jarzyna P, Lobatto ME, Calcagno C, Barazza A, Gordon, RE, Zanzonico P et al. Nanocrystal core high-density lipoproteins: a multimodality contrast agent platform. Nano Lett. 2008, 8, 3715–3723.

36 Cormode DP et al. Atherosclerotic plaque composition: analysis with multicolor CT and targeted gold nanoparticle. Radiology 2010, 256, 774–782.

37 Reuveni T, Motiei M, Romman Z, Popovtzer A, Popovtzer R. Targeted gold nanoparticles enable molecular CT imaging of cancer: an in vivo study. Int. J. Nanomedicine 2011, 6, 2859–2864.

38 Clark DP, Ghaghada K, Moding EJ, Kirsch DG, Badea CT. In vivo characterization of tumor vasculature using iodine and gold nanoparticles and dual energy micro-CT. Phys. Med. Biol. 2013, 58, 1683–1704.

39 Ashton JR, Clark DP, Moding EJ, Ghaghada K, Kirch DG, West JL, Badea CT Dual-energy micro-CT functional imaging of primary lung cancer in mice using gold and iodine nanoparticle contrast agents: a validation study. PLoS ONE 2014, 9, e88129.

40 Hainfeld, JF, O’Connor MJ, Dilmanian FA, Slatkin DN, Adams DJ, Smilowitz HM. Micro-CT Enables Microlocalisation and Quantification of Her2-Targeted Gold Nanoparticles within Tumour Regions. Br. J. Radiol. 2011, 84, 526–533.

41 Biswas, A.; Gkikas, M. Hormone-Coated Nanocontrast Agent Promotes ER+ Breast Cancer Cell Detection. Mater. Adv. 2026, 7, 4081–4092.

42 Gkikas, M.; Dadiotis, E.; Zaka, M.; Aly, N.; Chan, K.; Logothetis, D. E. Ion Channel Nano-Diagnostics for ER+ Breast Cancer. J. Biol. Chem. 2026, 302, 113623.

43 Zhou Y, Yan L, Maji T, Lévêque G, Gkikas M, Fytas G. Harnessing polymer grafting to control the shape of plasmonic nanoparticles. J. Appl. Phys. 2020, 127, 074302.

44 Farrokhi, T.; Gkikas, M. NanoGraphene Clot: A New Fibrinogen-Mimic Hemostatic Material. ACS Appl. Mater. Interfaces 2024, 16, 34783–34797.

45 Marjolijn N et al. Preclinical Characterization of ^111^In-DTPA-Trastuzumab. Br. J. Pharmacol, 2004, 143, 99–106.

46 Li; M.; Guo, X.; Verma, A.; Rudkouskaya, A.; McKenna, A. M.; Intes, X; Wang, G.; Barroso, M. Contrast-Enhanced Photon-Counting Micro-CT of Tumor Xenograft Models. Phys. Med. Biol. 2024, 69, 155011.

47 Verma, A.; Pandey, V.; Sherry, C.; Humphrey, T.; James, C.; Matteson, K.; Smith, J. T.; Rudkouskaya, A.; Intes X,; Barroso, M. Fluorescence Lifetime Imaging for Quantification of Targeted Drug Delivery in Varying Tumor Microenvironments. Adv Sci. 2024, 12, 2403253.

