## Supplementary Information for "Trastuzumab-Loaded Nano-Contrast Agent Advances HER2+ Breast Cancer Detection"


Cumulative **TGA Table** for **C12-S-AuNPs**

| Sample | Decomp. T1 (ºC) | Weight Loss 1 (%) | Decomp. T2 (ºC) | Weight Loss 2 (%) |
| --- | --- | --- | --- | --- |
| 1 | 307.3 | 11.4 | - | - |
| 2 | 296.9 | 11.7 | - | - |
| 3 | 299.6 | 12.0 | - | - |
| Ave | **301** ± 5 | **11.7** ± 0.3 | - | - |

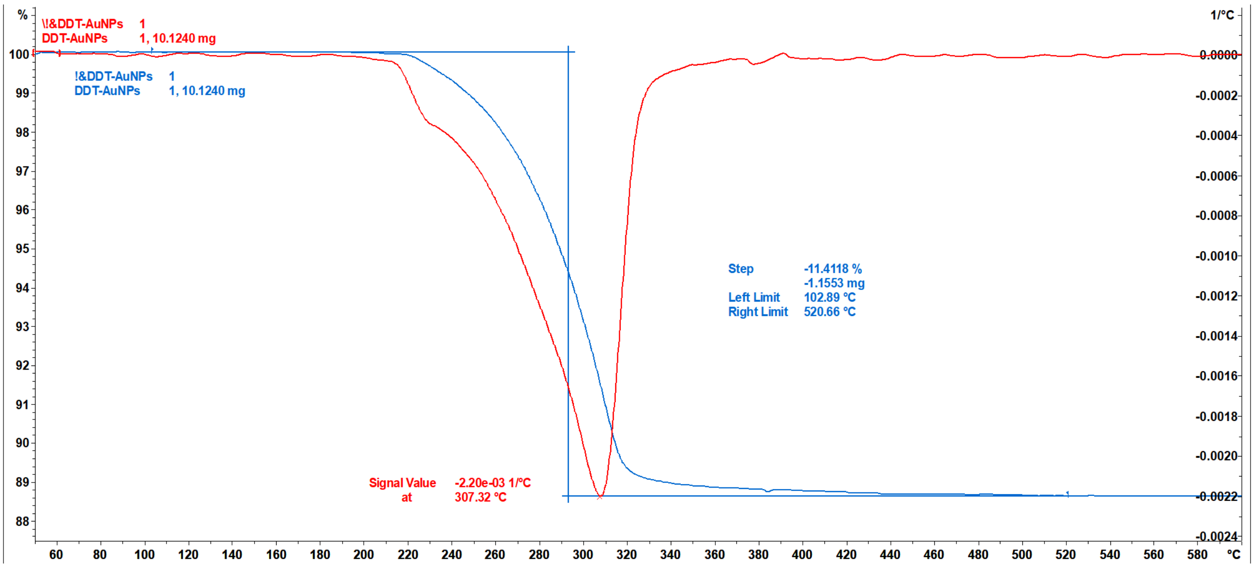


TGA of C12-S-AuNPs #1

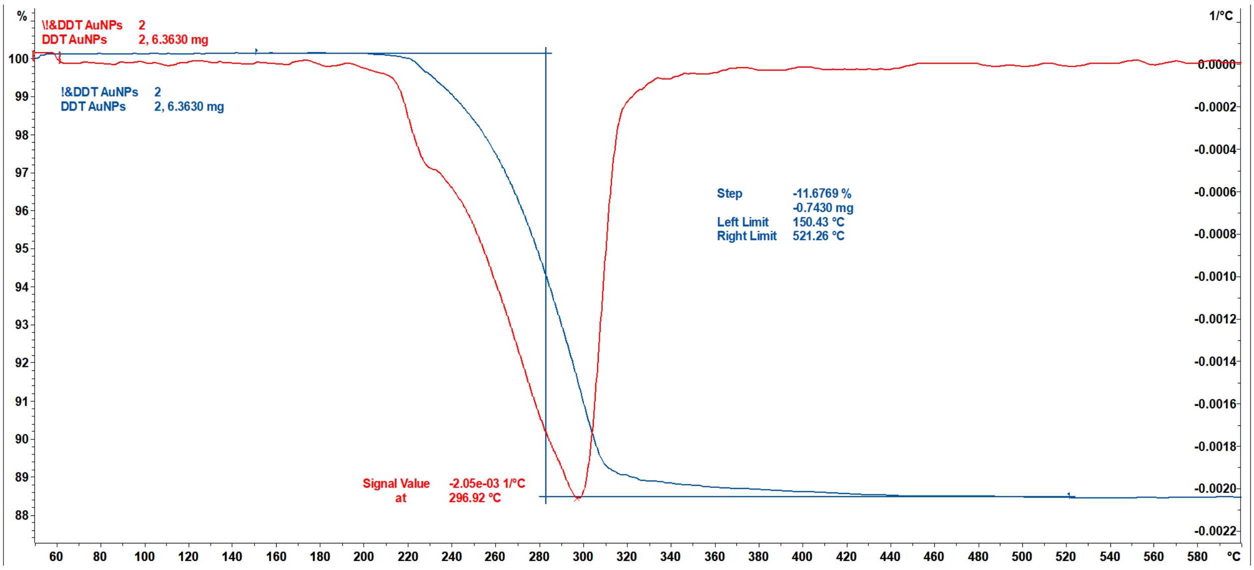


TGA of C12-S-AuNPs #2

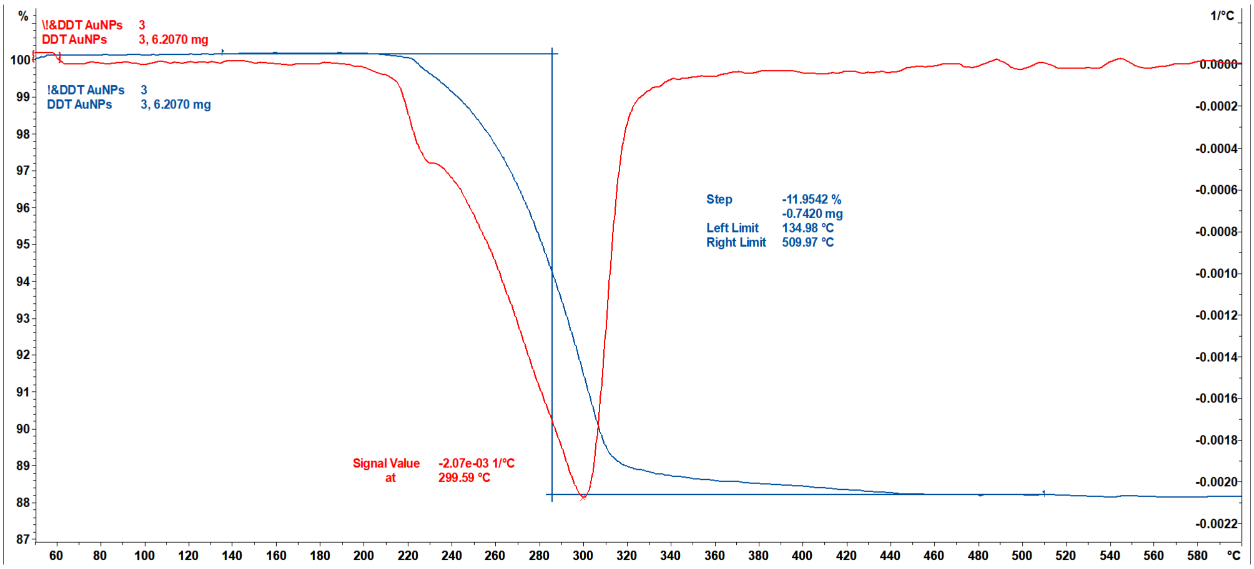


TGA of C12-S-AuNPs #3

**Figure S1**. TGA graphs of C12-S-AuNPs.

Cumulative **TGA Table** for **HOOC-PEG-SH**

| Sample | Decomp. T1 (ºC) | Weight Loss 1 (%) | Decomp. T2 (ºC) | Weight Loss 2 (%) |
| --- | --- | --- | --- | --- |
| 1 | - | - | 416.1 | 96.8 |
| 2 | - | - | 415.8 | 96.6 |
| 3 | - | - | 415.2 | 96.4 |
| Ave | - | - | **416** ± 1 | **96.6** ± 0.2 |

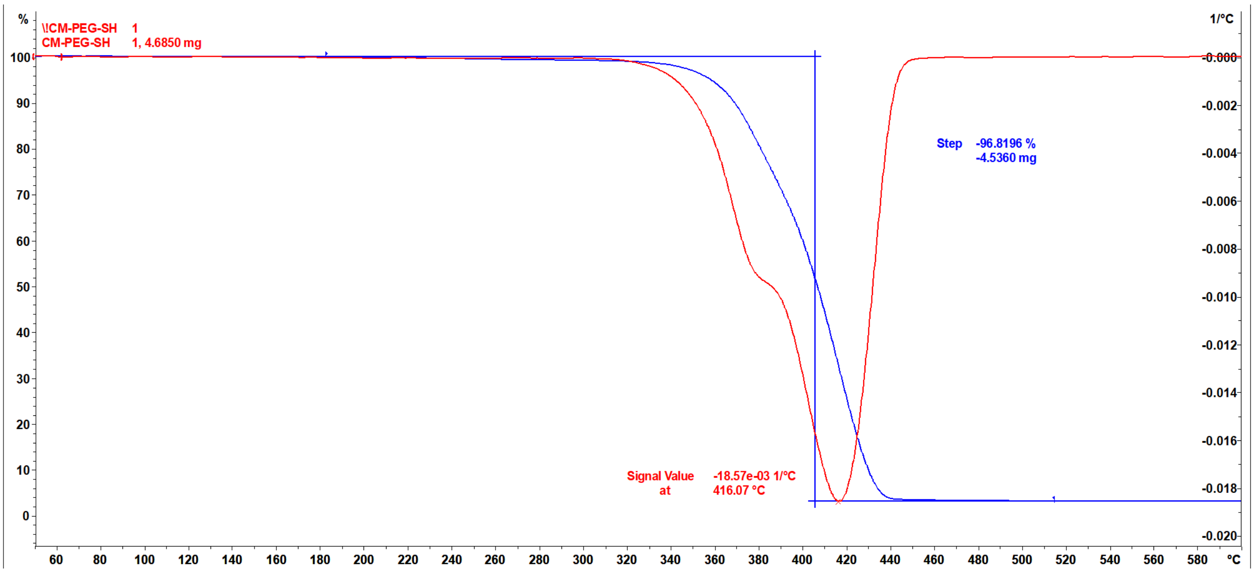


TGA of HOOC-PEG-SH #1

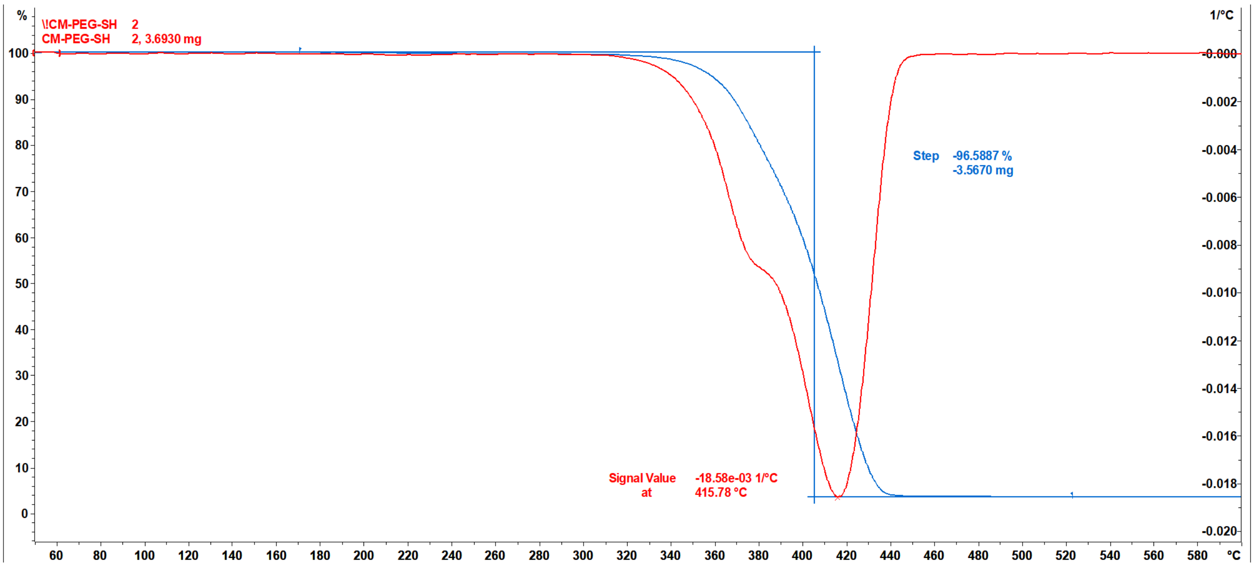


TGA of HOOC-PEG-SH #2

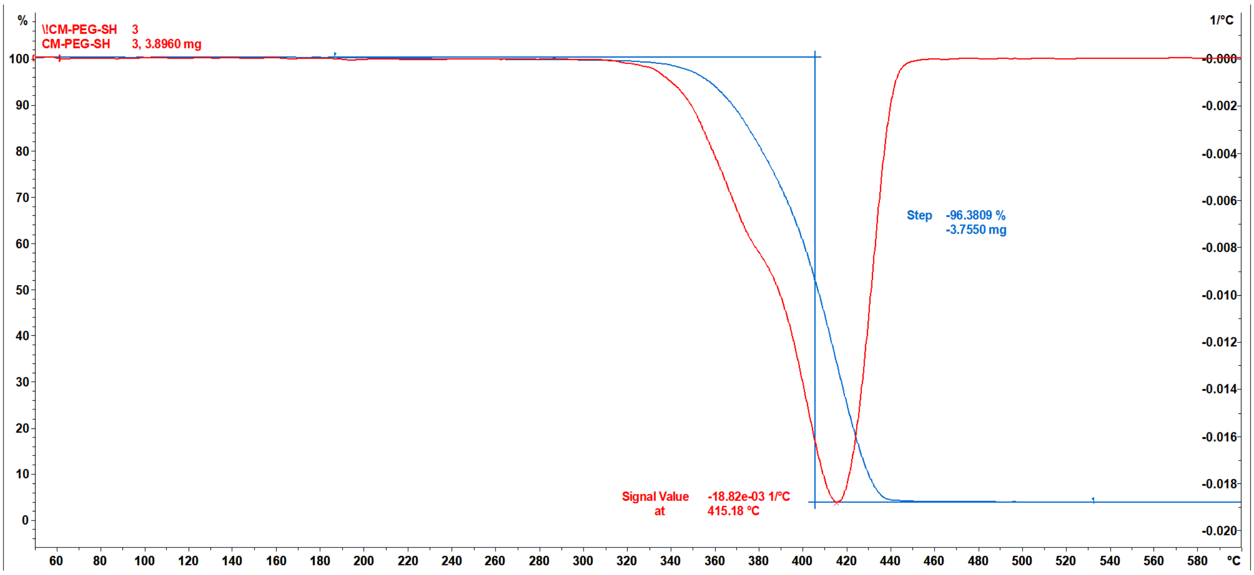


TGA of HOOC-PEG-SH #3

**Figure S2**. TGA graphs of **HOOC-PEG-SH**.

### Cumulative **TGA Table** for **HOOC-PEG-AuNPs (pure)**

| Sample | Decomp. T1 (ºC) | Weight Loss 1 (%) | Decomp. T2 (ºC) | Weight Loss 2 (%) |
| --- | --- | --- | --- | --- |
| 1 | 281.8 | 8.6 | 403.9 | 26.9 |
| 2 | 283.0 | 8.4 | 402.1 | 26.7 |
| 3 | 280.3 | 8.5 | 401.5 | 26.9 |
| Ave | **282** ± 1 | **8.5** ± 0.1 | **403** ± 1 | **26.8** ± 0.1 |

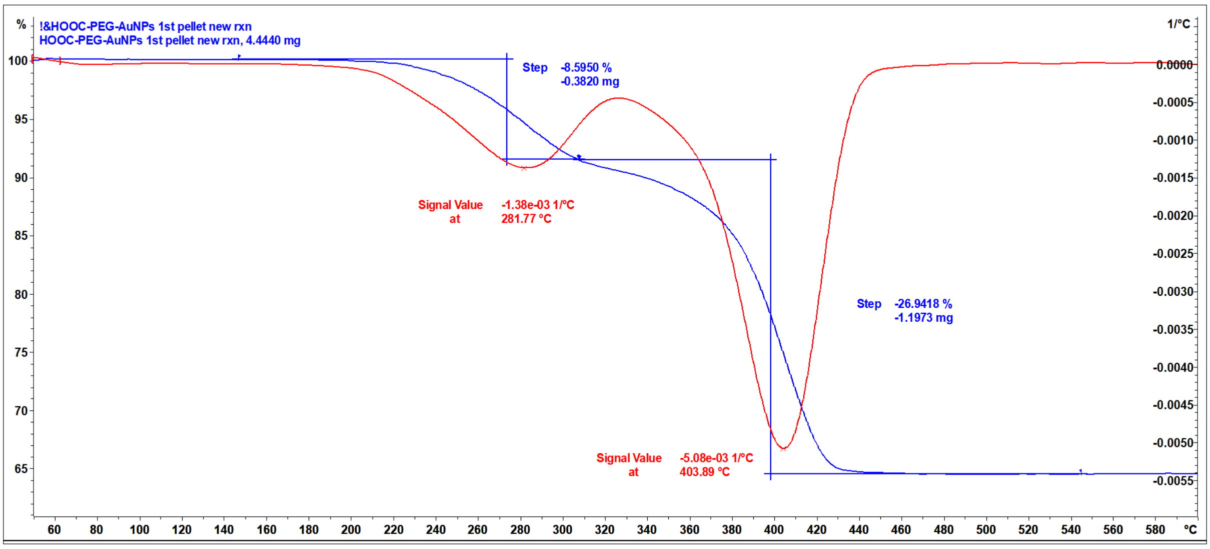


HOOC-PEG-AuNPs (pure) #1

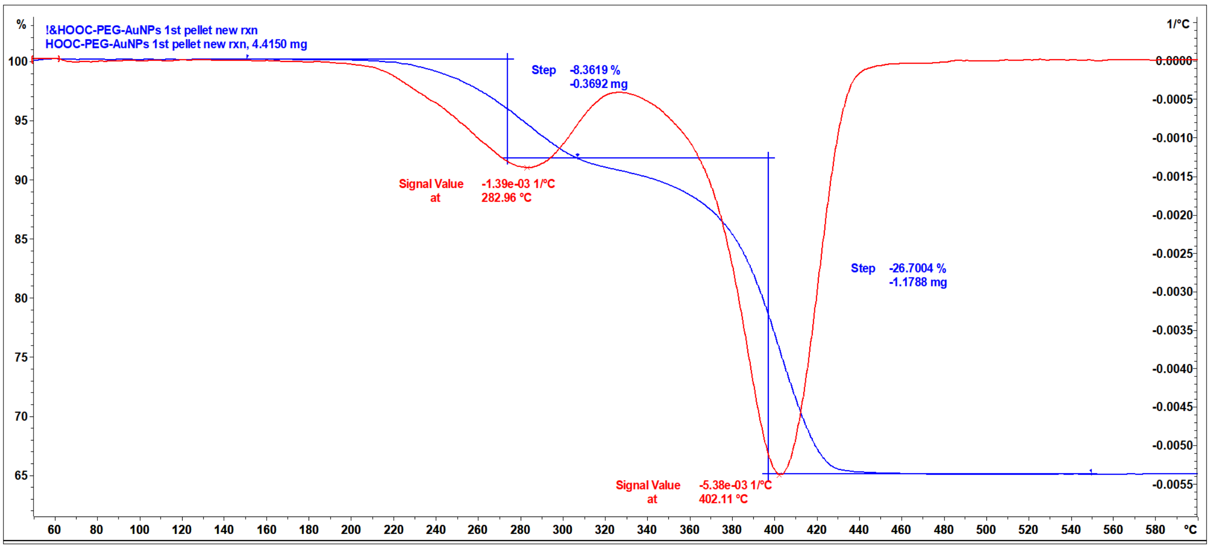


HOOC-PEG-AuNPs (pure) #2

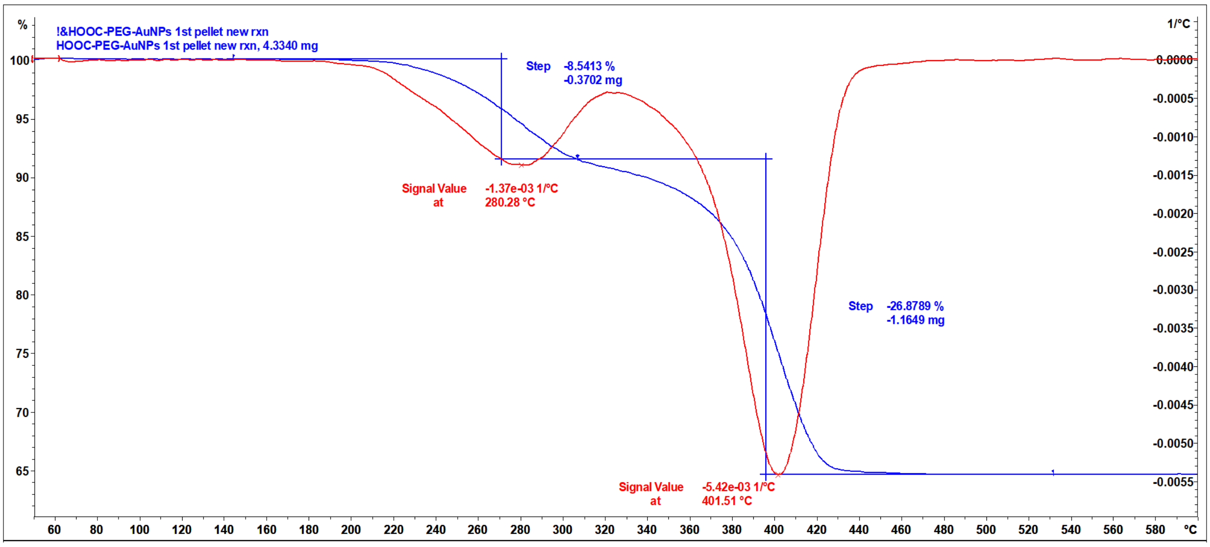


HOOC-PEG-AuNPs (pure) #3

**Figure S3.** TGA graphs of purified from free polymer chain HOOC-PEG-AuNPs.

Cumulative **TGA Table** for ***Tzm*-PEG-AuNPs**

| Sample | Decomp. T1 (ºC) | Weight Loss 1 (%) | Decomp. T2 (ºC) | Weight Loss 2 (%) | Decomp. T2 (ºC) | Weight Loss 2 (%) |
| --- | --- | --- | --- | --- | --- | --- |
| 1 | 242.3 | 4.7 | 333.5 | 19.2 | 419.6 | 26.1 |
| 2 | 240.2 | 4.3 | 340.0 | 20.6 | 421.1 | 26.2 |
| Ave | **241** ± 2 | **4.5** ± 0.3 | **337** ± 4 | **20.0** ± 1.2 | **420** ± 1 | **26.1** ± 0.1 |

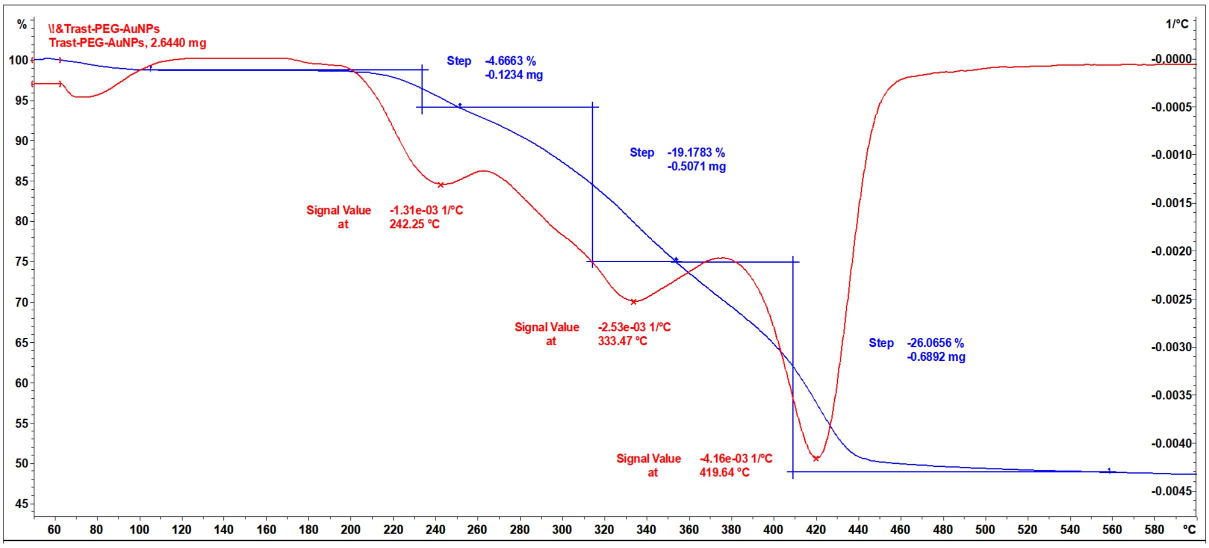


*Tzm*-PEG-AuNPs #1

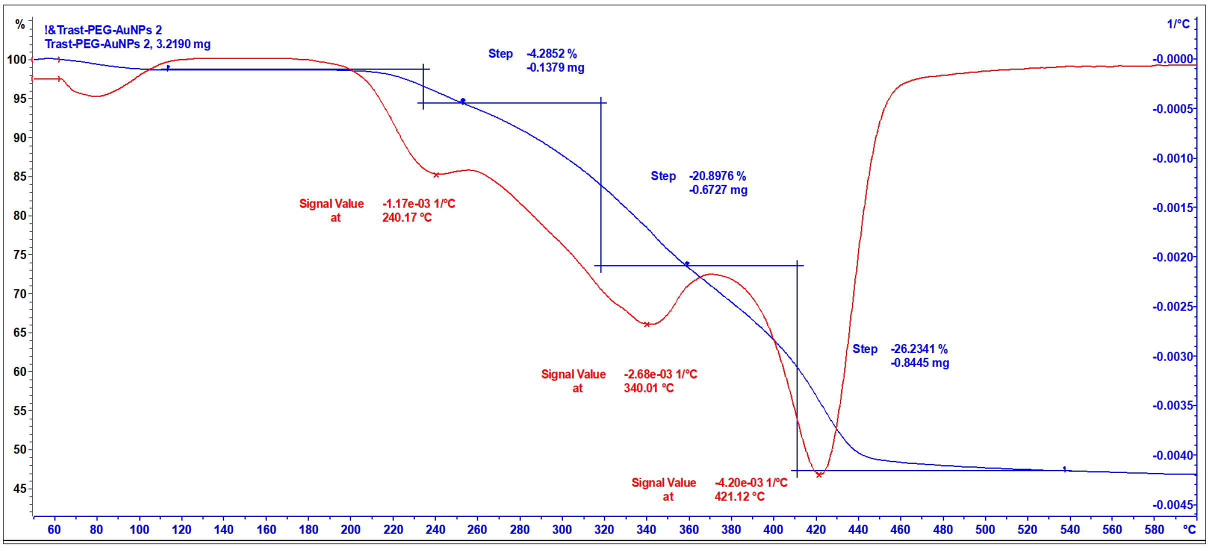


*Tzm*-PEG-AuNPs #2

**Figure S4** TGA graphs of *Tzm*-PEG-AuNPs.

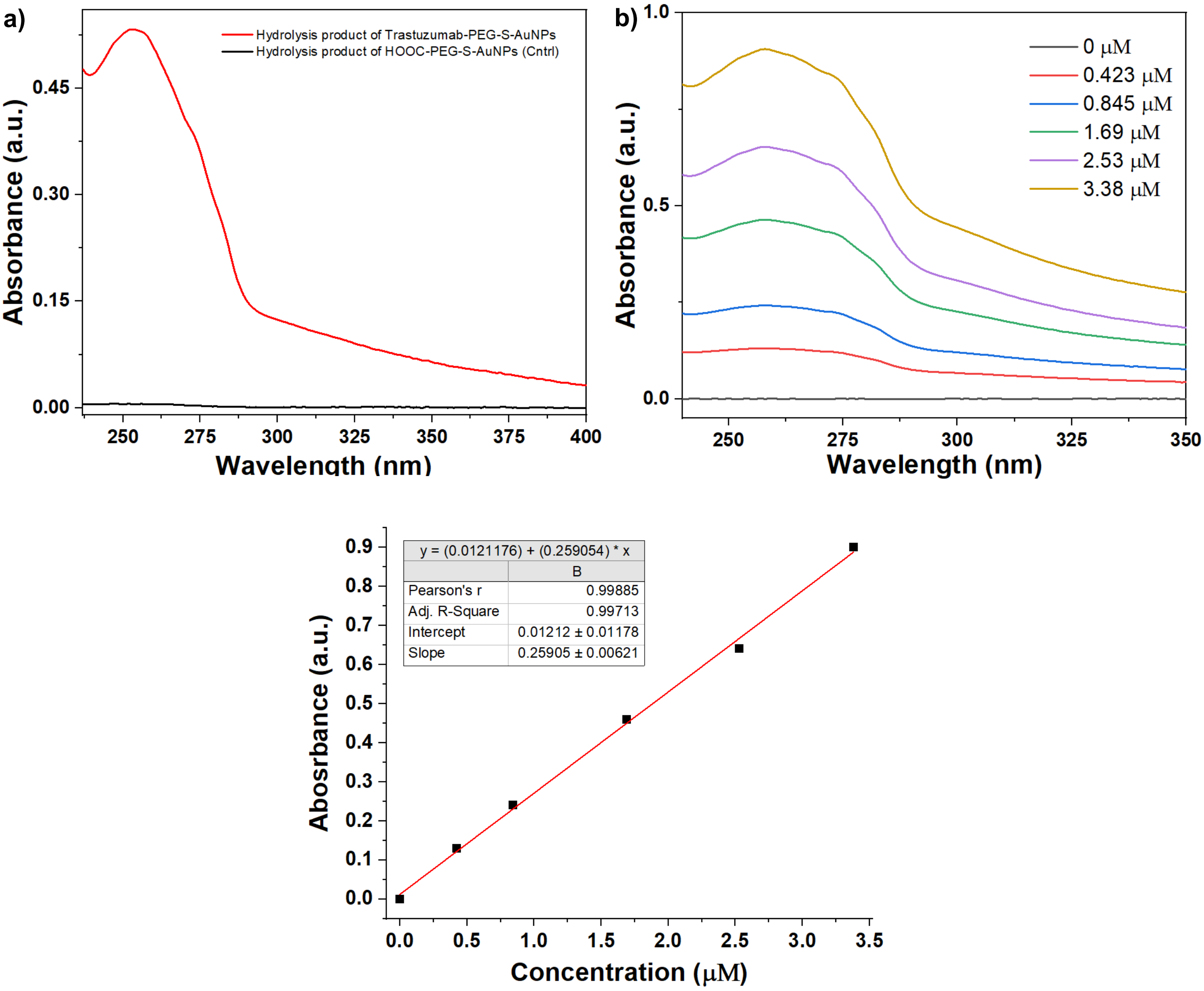


**Figure S5**. **a)** Hydrolysis product of *Tzm*-PEG-AuNPs (red) and HOOC-PEG-AuNPs (black) in water; **b)** Hydrolysis product of *Tzm* at different concentrations in water, along with **c)** its calibration curve with a maximum absorbance at 254 nm.

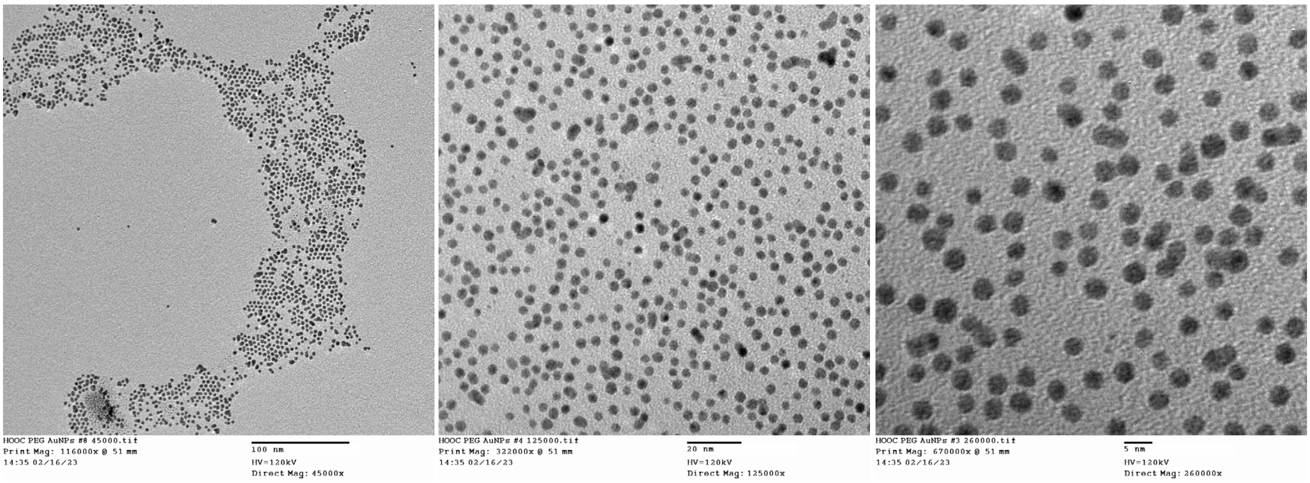


**Figure S6**. TEM images of **3.2** ± 0.4 **nm** HOOC-PEG-AuNPs at 0.5 mg/mL in water. The examined magnitudes (left to right) were 45000x, 125000x and 260000x.

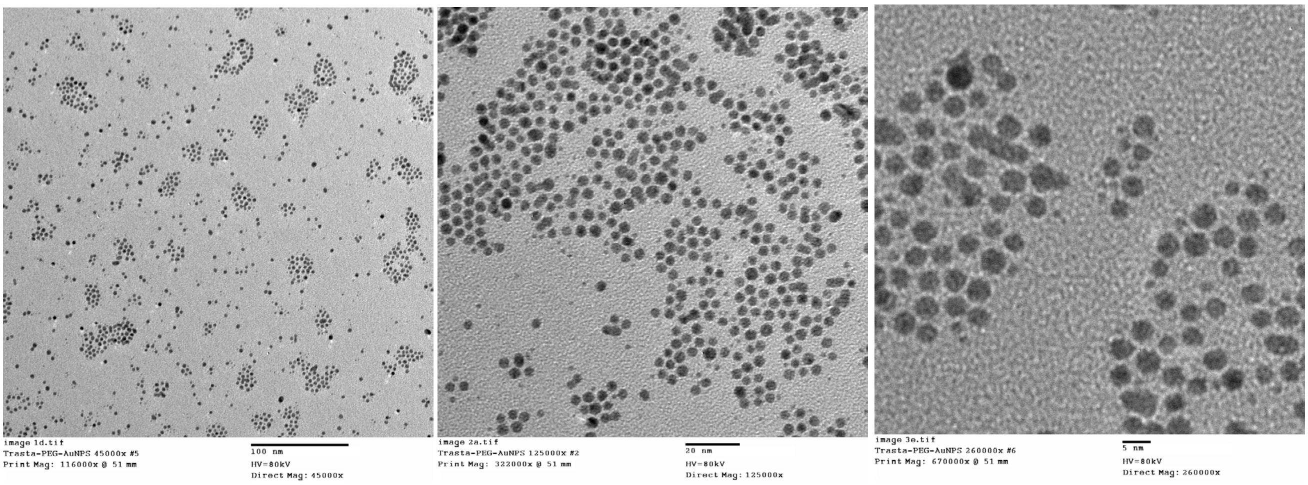


**Figure S7**. TEM images of **3.5** ± 0.7 **nm** *Tzm*-PEG-AuNPs at 0.5 mg/mL in water. The examined magnitudes (left to right) were 45000x, 125000x and 260000x.

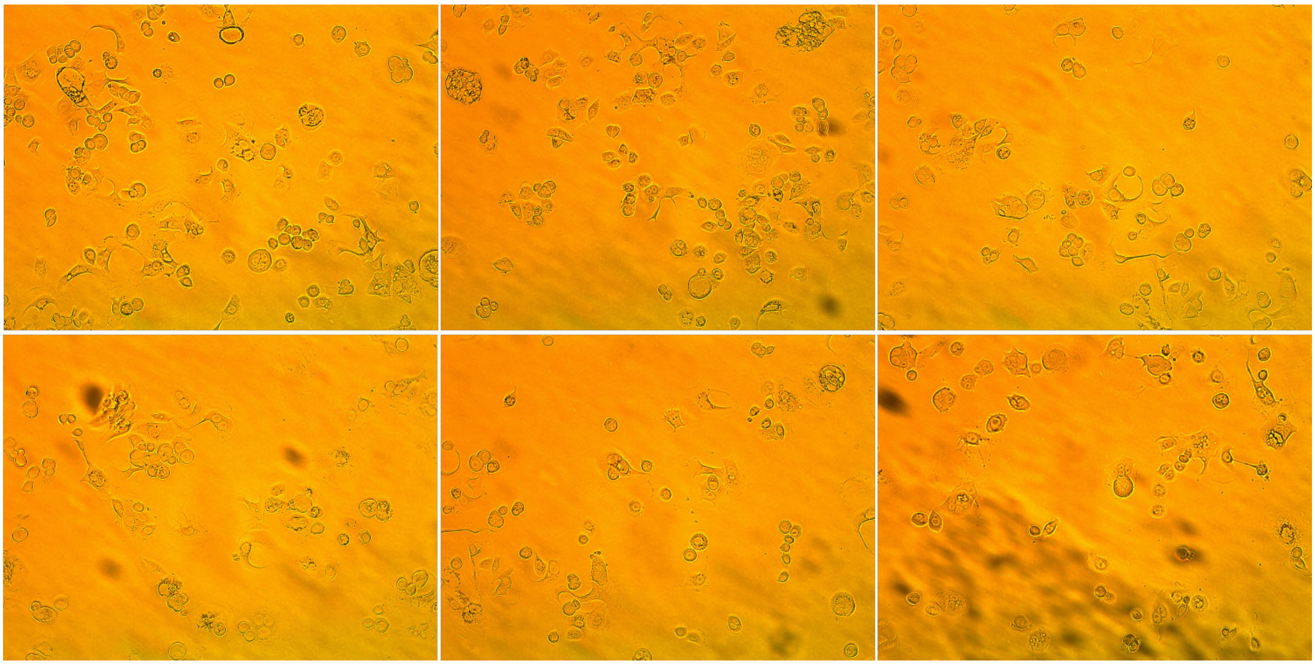

**Figure S8**. Optical images of AU565 cells co-incubated with RMPI medium only.

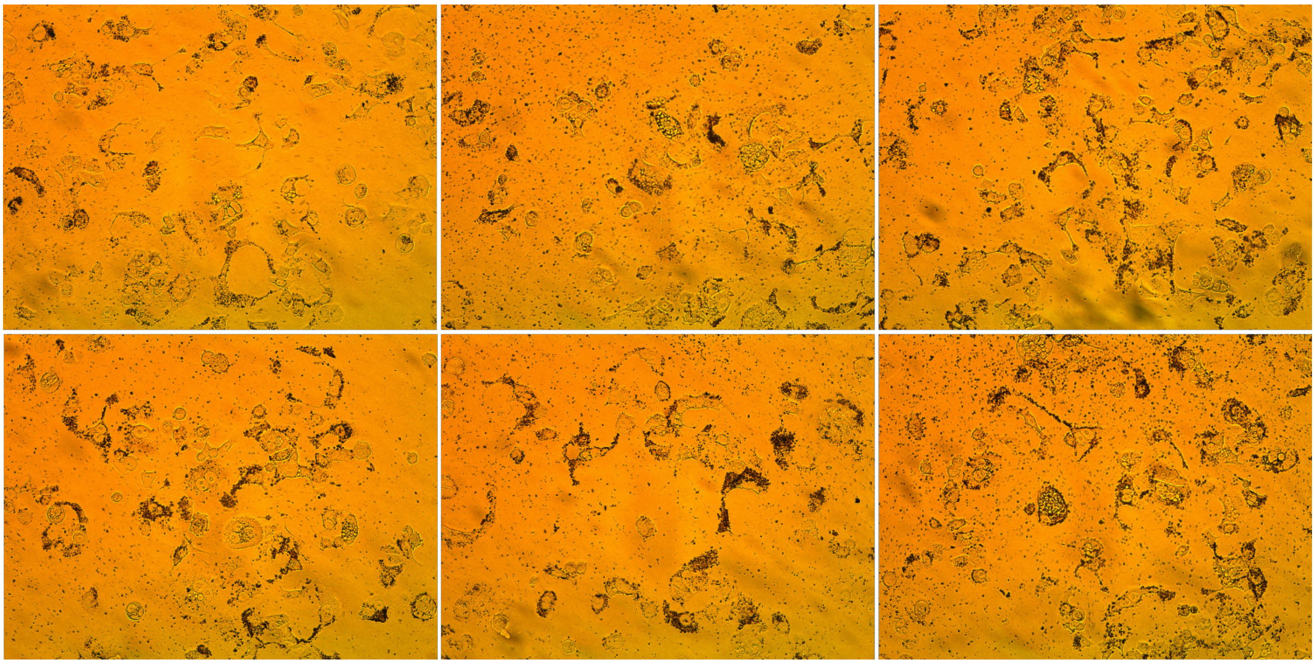

**Figure S9**. Optical images of HER2+**AU565** cells incubated with *Tzm*-PEG-AuNPs in media at 250 μg Au/mL. Strong *Tzm*-NP/cell association is shown (Gkikas lab).

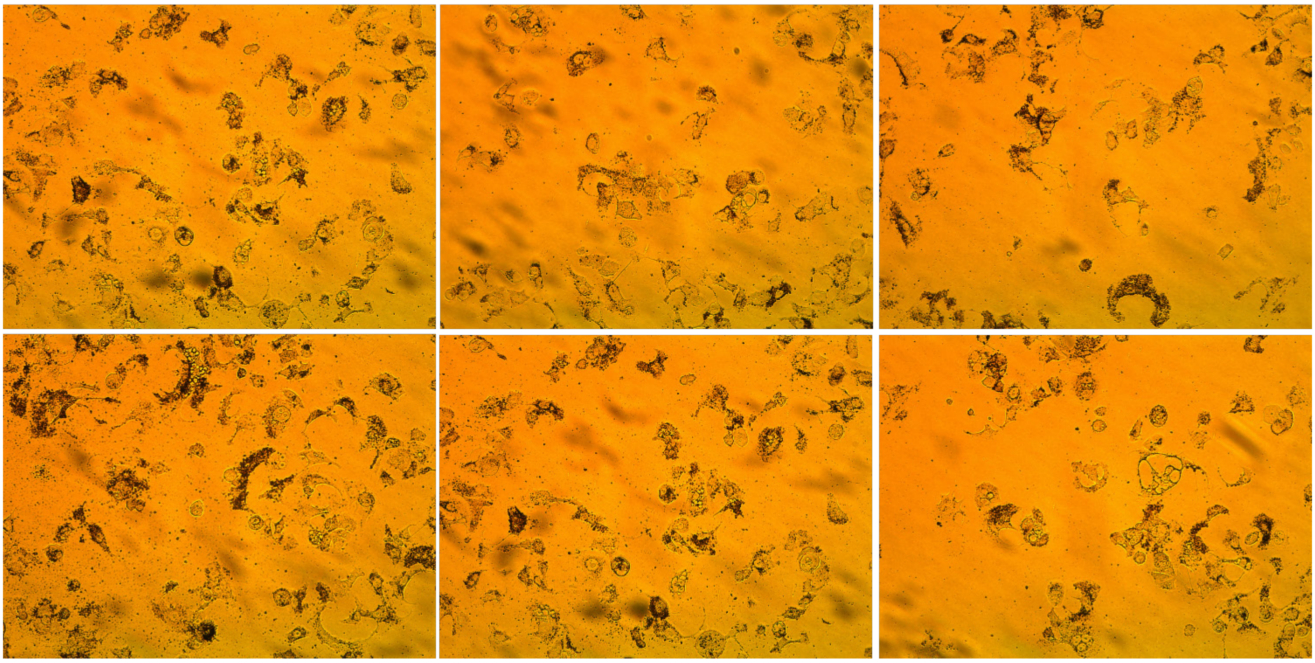

**Figure S10**. Optical images of HER2+**AU565** cells incubated with *Tzm*-PEG-AuNPs in media at 500 μg Au/mL. Strong *Tzm*-NP/cell association is shown (Gkikas lab).

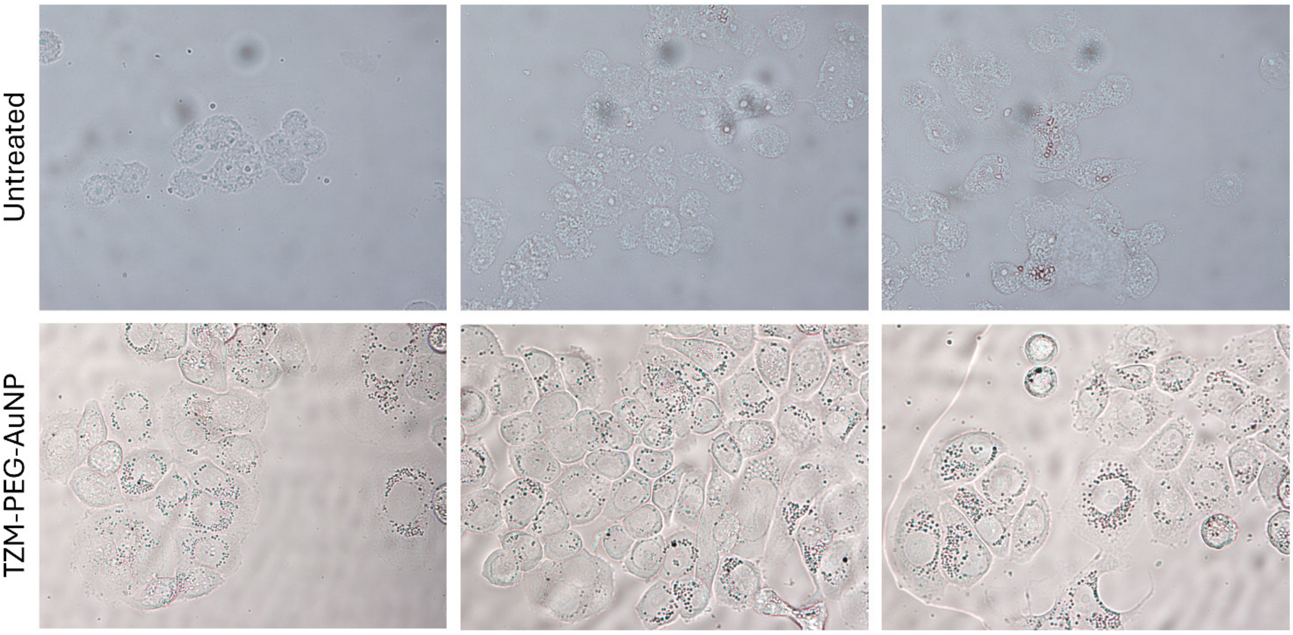


**Figure S11**. Optical images of **AU565** cells incubated with media only (untreated) and with *Tzm*-PEG-AuNPs at 10 μg Au/mL in media (Barroso lab; “single-hit”).

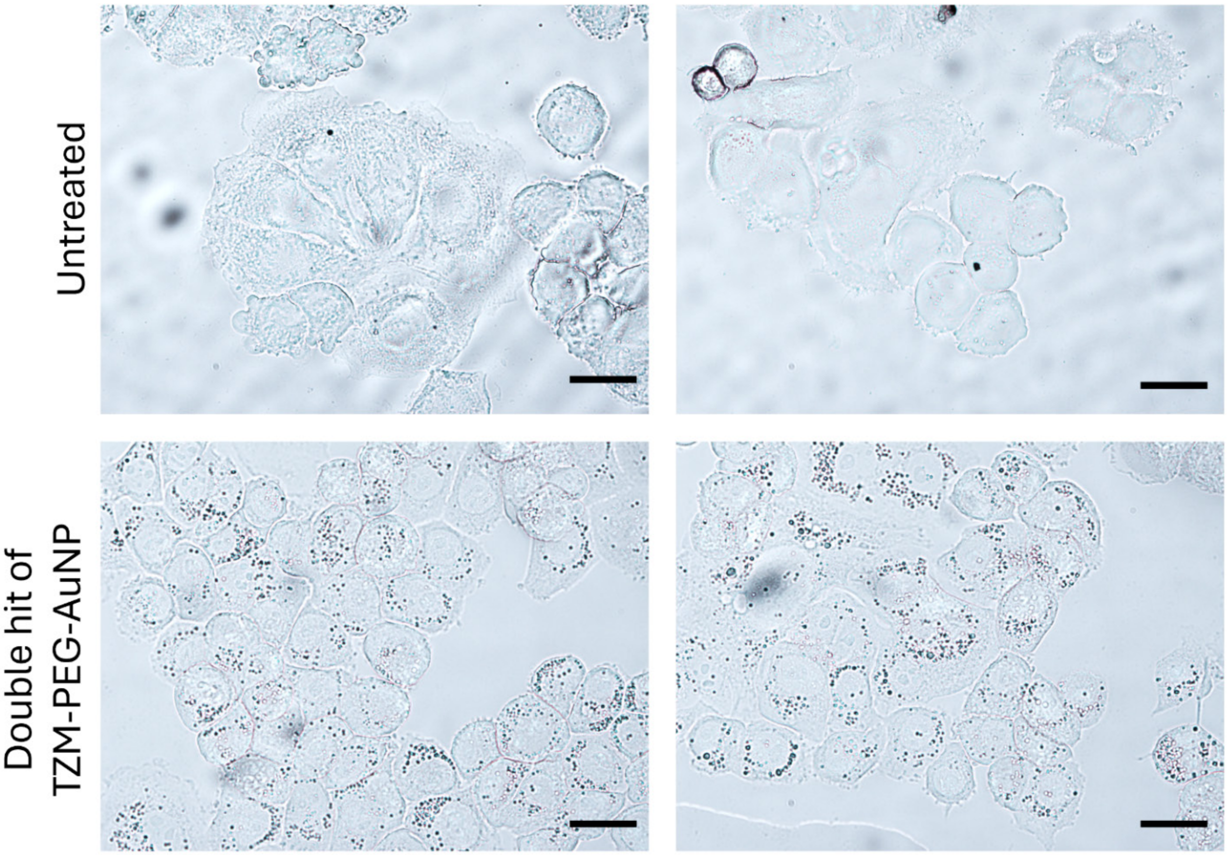


**Figure S12**. Optical images of **AU565** cells incubated with media only (untreated) and with *Tzm*-PEG-AuNPs at 10 μg Au/mL in media (Barroso lab; “double-hit”). Scale bar = 30 μm.

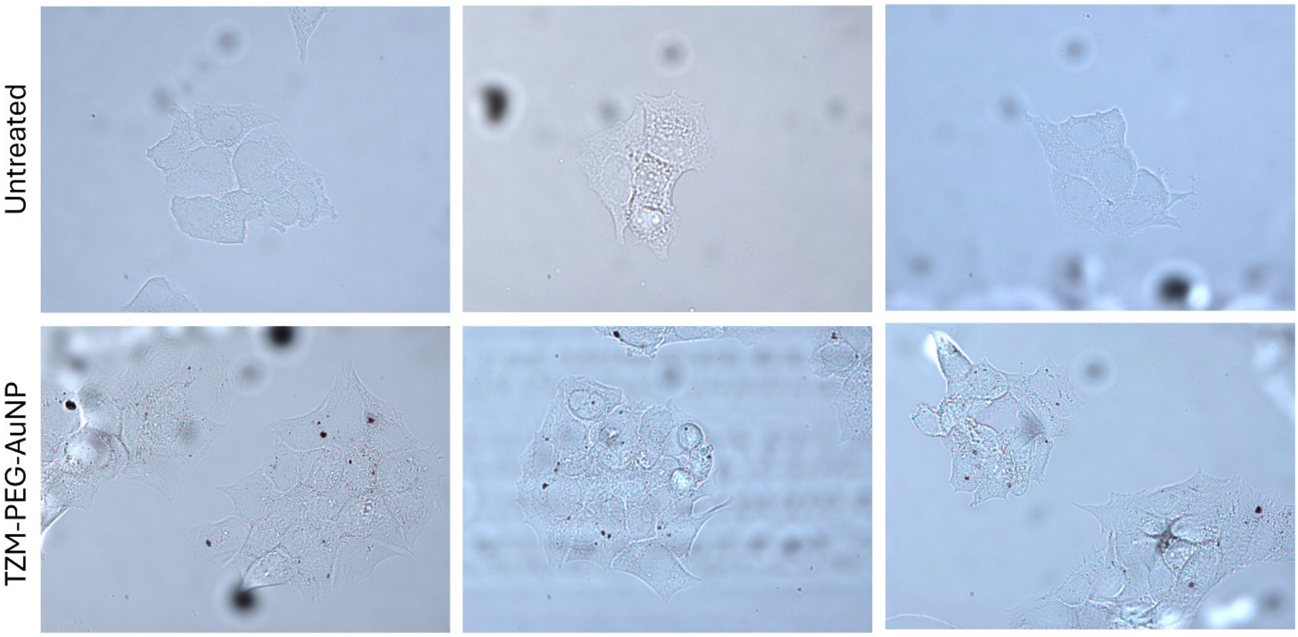


**Figure S13**. Optical images of **BT474** cells incubated with media only (untreated) and with *Tzm*-PEG-AuNPs at 10 μg Au/mL in media (Barroso lab; “single-hit”).

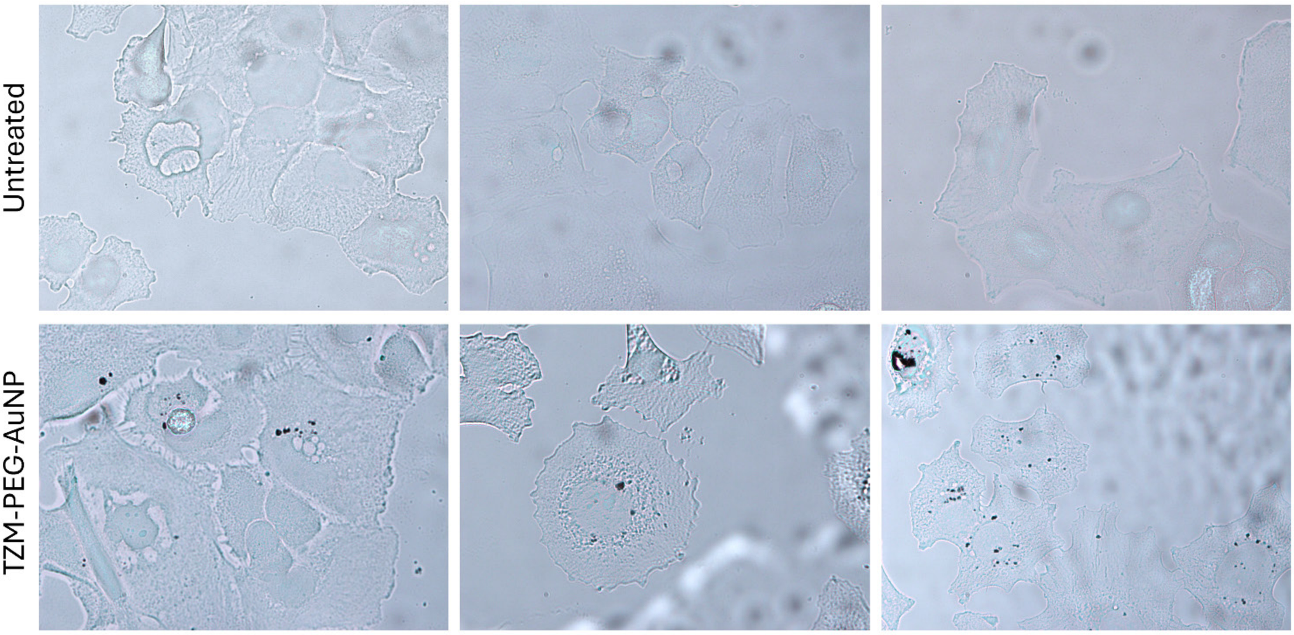


**Figure S14**. Optical images of **HCC1954** cells incubated with media only (untreated) and with *Tzm*-PEG-AuNPs at 10 μg Au/mL in media (Barroso lab; “single-hit”).

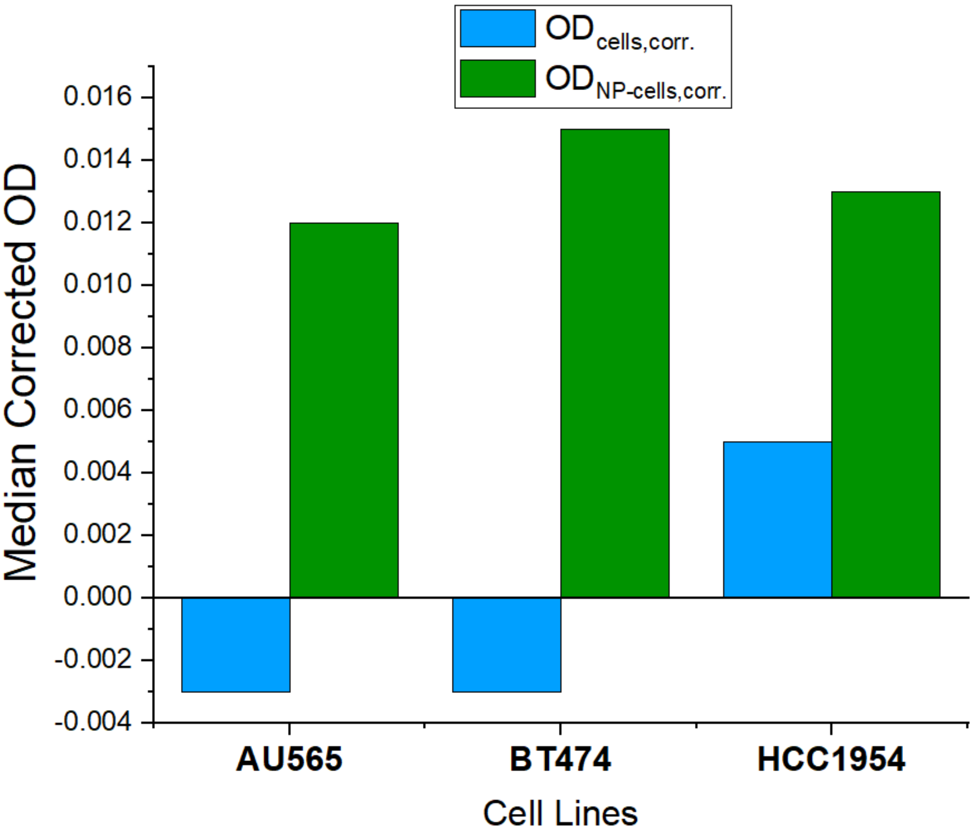


**Figure S15**. Quantitative optical image analysis (background-corrected median OD increase) of HER2+ cell lines AU565, BT474, and HCC1954 cells treated (green) with *Tzm*-PEG-AuNPs at 10 μg Au/mL relative to untreated (light blue) cells. All measurements were quantified using the same oval ROI with ImageJ software and corrected over median background optical signal of untreated and treated cells. The following number of cells were examined: AU565 (11 cells), BT474 (10 cells), and HCC1954 (11 cells).

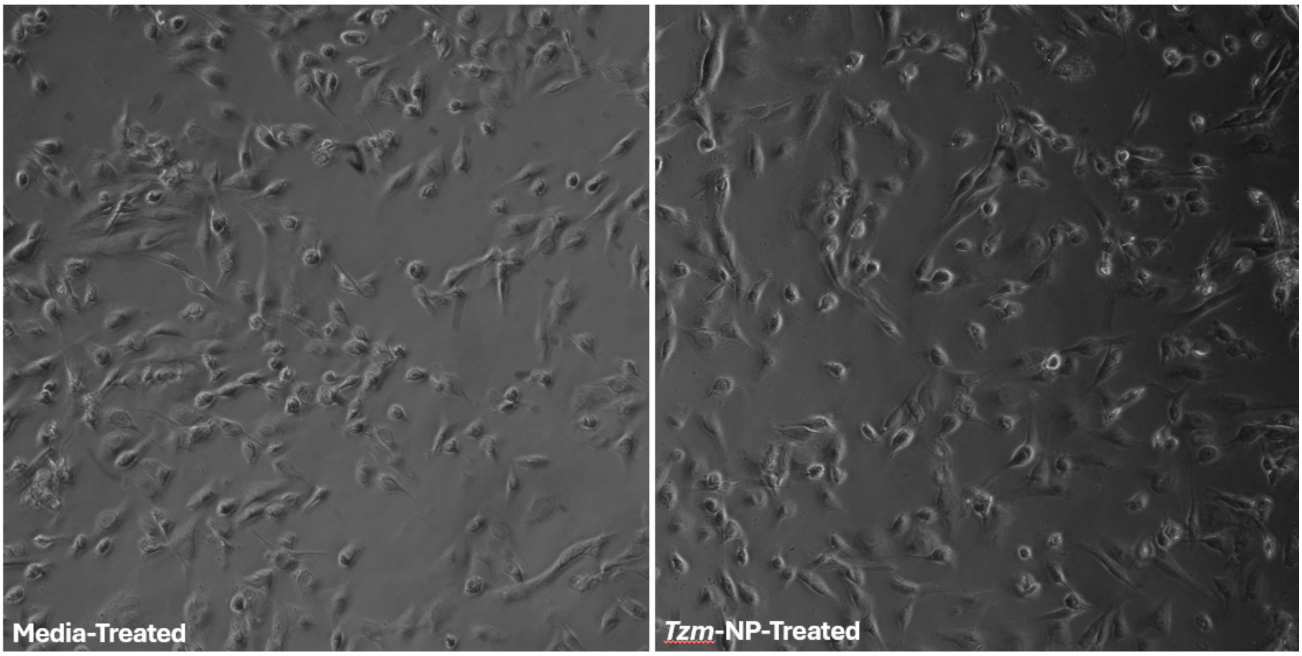


**Figure S16**. Optical images of TNBC cells MDA-MB-231 incubated in media without and with *Tzm*-PEG-AuNPs at 10 μg Au/mL for 18 hours.
